# Trajectory reorientation reflects the dynamics underlying motor-cognitive modulation in working memory

**DOI:** 10.64898/2026.12.05.771615

**Authors:** Amir-Abbas Khanbeigi, Shruti Garg, Marta Czime Litwińczuk, Laura M. Parkes, Mojtaba Madadi Asl, Yasser Roudi, Caroline A. Lea-Carnall

## Abstract

Everyday behaviour often engages working memory and motor control together. In working memory tasks that require a motor response, it remains unclear how the preceding action relates to performance as memory load changes. We combine trial-level behavioural analysis with functional MRI in neurotypical adolescents and a neurodiverse cohort of adolescents with neurofibromatosis type 1. Following a button press, both groups respond more slowly on the next trial, whereas changes in accuracy vary with working memory load and participant group. We measure how sharply cortical activity changes direction in state space using the trajectory reorientation angle. Following a press, this angle decreases under higher load, with no detectable reduction under low load. Together, these findings suggest that cortical trajectory geometry is sensitive to the interplay between motor response history and working memory load. This geometric framework can guide mechanistic studies of how working memory and action interact in human cognition.

## 1 Introduction

Working memory underpins a range of higher-order cognitive functions and plays a fundamental role in learning, reasoning, and fluid intelligence [1–3]. Everyday behaviour routinely draws on several functions at once, including working memory, decision-making, and motor control [4,5]. An integrated account of human cognition therefore requires understanding how these functions influence one another when engaged together and how partially shared neural circuits can support their concurrent demands [6–10]. Working memory tasks that require a motor response offer a way to examine one such interaction as they rely on the coordination and interaction of cognitive and motor systems [11–14]. Studying motor–cognitive interference in this setting allows us to ask under what conditions the demands of preparing and executing an action compete with those of updating working memory, and how this competition may affect subsequent performance.

Although regional activation and functional connectivity provide important insights into the neural substrates of working memory [15–18], they offer a relatively static description of neural activity. Working memory also involves the dynamic evolution of whole-brain activity, which is conceptualised as a trajectory through a high-dimensional state space [8, 19–25] and can be characterised using concepts from dynamical systems theory and complex systems physics [26, 27]. Analysing brain-state trajectories has proved informative across a range of questions in functional magnetic resonance imaging (fMRI), for example by revealing transitions between attention-related brain states [28], showing how the evolution of brain states varies with attention [29], tracing the convergence of brain states with practice [30], and identifying event boundaries [31].

The direction of a trajectory through state space and its reorientation over time have been studied in dynamical systems theory [32–36]. These concepts have also been used to examine how brain-state trajectories change direction as cognitive demands vary, following external stimuli, and around the time of motor responses. In large-scale recordings, trajectory analyses have revealed resting-state stability [37], attention-related changes in trajectory direction [29] and curvature differences during face processing in psychosis [38]. In local recordings, they have identified stable memory representations across distraction [20], trajectory straightening in visual cortex [39], distinct phases of seizure development [40], and wave-related rotations during reaching [41]. This breadth of application motivates us to ask whether trajectory reorientation also reflects the relationship between motor response history and working memory performance.

Previous studies have demonstrated that executing or withholding a motor response can influence performance on subsequent trials across a wide range of cognitive tasks, including go/no-go, task switching, and visual search paradigms [42–45]. Trial history can also modulate subsequent performance in working memory tasks as [46] showed that familiarity arising from lure trials (non-targets that match an item at the wrong lag) not only interferes with updating the sequence of stimuli but also affects behavioural performance on subsequent trials. However, the specific contribution of a preceding motor response to subsequent working memory performance remains poorly characterised. In particular, it is unclear whether executing a motor response selectively affects subsequent accuracy, reaction time, or both, and whether these effects depend on working memory demands. Moreover, the neural dynamics underlying such post-response modulation remain largely unknown.

To investigate the interactions between motor responses and cognitive performance during working memory, and to examine how these interactions are reflected in brain-state trajectory reorientation, it is informative to compare populations with different working memory profiles. Here, we focus on neurofibromatosis type 1 (NF1), a genetic neurodevelopmental condition associated with difficulties in working memory and motor coordination [47–55]. Studies of the broader neurodevelopmental profile of NF1 have also documented variation in autistic traits and symptoms of attention-deficit/hyperactivity disorder (ADHD). Autistic trait scores were continuously distributed across individuals with NF1 [56]. Among children and adolescents with NF1, ADHD symptom ratings fell within the typical range in 46% of assessments, while the remaining assessments showed either predominantly inattentive symptoms or elevations of varying severity in both inattention and hyperactivity/impulsivity [57].

Together, these findings highlight the neurodiversity of the NF1 population, in which individuals differ in both the degree and the pattern of neurodevelopmental traits. Comparing participants from this population with neurotypical controls allows us to examine whether motor-cognitive modulation of working memory performance differs between groups and whether any such differences are associated with brain-state trajectory reorientation. A further advantage of studying NF1 is that this diversity occurs in the context of a single-gene condition [58, 59], providing a genetically constrained setting in which to investigate the brain dynamics linking motor responses to working memory performance.

In this study, we investigate whether brain state trajectory reorientation captures trial-level variation in working memory performance and the neural dynamics of motor-cognitive interference. We introduce the experimental imaging study and define trial-level scenarios of post-motor modulation of working memory performance in neurotypical controls and NF1 participants. We summarise behavioural outputs and show how trajectory reorientation characterises different task outcomes. We then comprehensively examine behavioural patterns across post-motor response scenarios in 0-back and 2-back tasks and investigate how trajectory reorientation relates to these patterns, particularly in the more demanding 2-back task. Finally, we decompose changes in the brain-state vector into phase- and amplitude-related components and examine how each relates to trajectory reorientation. We find that phase dynamics capture patterns of post-response reorientation that global phase synchrony alone does not explain. Together, these findings link behavioural outcomes to the evolving geometry of brain-state trajectories and offer new insight into the relationship between motor-response history and cognitive performance during working memory.

## 2 Results

### 2.1 Overview of the framework

We investigated motor-cognitive interference in a working memory task in two adolescent populations: 26 neurotypical controls and 51 adolescents with NF1 [47–50]. Functional MRI (fMRI) data were acquired using a 3T scanner (see Methods for details), and preprocessed blood-oxygen-level-dependent (BOLD) signals were parcellated into 300 cortical regions of interest (Fig. 1 a, b).

**Figure 1:**
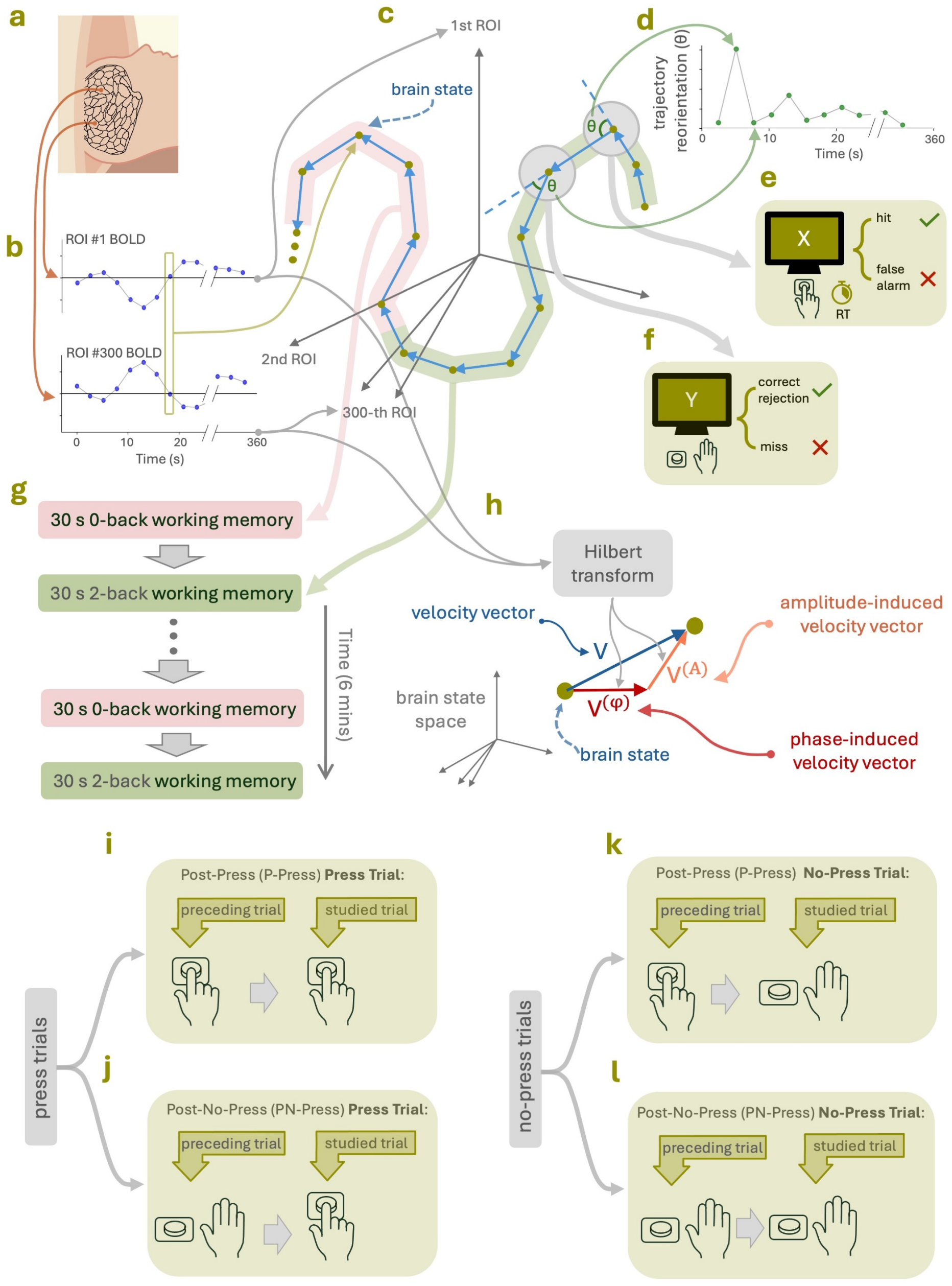
**a, b,** fMRI data acquired using a 3T scanner from 26 neurotypical controls and 51 adolescents with neurofibromatosis type 1 (NF1) were preprocessed and parcellated into 300 cortical regions of interest (ROIs), yielding regional blood-oxygen-level-dependent (BOLD) time series. **c,** Regional BOLD signals define the brain state vector at each time point, forming a trajectory through the whole-brain state space. Points represent successive brain states, and blue arrows indicate velocity vectors. **d,** The trajectory reorientation angle, *θ*, quantifies the change in direction between consecutive velocity vectors, yielding a time series of trajectory reorientation. **e, f,** Working memory trials are temporally aligned with the trajectory reorientation time series. Press trials comprise hits and false alarms, with reaction time (RT) measured (**e**); no-press trials comprise correct rejections and misses, with no reaction time (**f**). **g,** The task comprises six blocks, each containing 30 s of 0-back and 30 s of 2-back working memory, for a total duration of 6 min. The colour-matched segments (pink and green segments) indicate 0-back and 2-back periods on the brain state trajectory in **c**. **h,** The Hilbert transform is applied to the regional BOLD time series to calculate Hilbert phase. The velocity vector, *V*, is decomposed into amplitude-induced, *V* ^(^*^A^*^)^, and phase-induced, *V ^(φ)^*, velocity vectors, such that *V* = *V* ^(^*^A^*^)^ + *V* ^(*φ*)^. **i–l,** Trials are classified according to the response in the current and immediately preceding trials: *p-press press*, a press following a press (**i**); *pn-press press*, a press following a no-press (**j**); *p-press no-press*, a no-press following a press (**k**); and *pn-press no-press*, a no-press following a no-press (**l**). These four scenarios are used to investigate the relationship between trajectory reorientation and motor-cognitive interference.

Pre-processed BOLD signals were used to construct the whole-brain state space in which the brain state vector evolves over time (Fig. 1 b, c). At each time point, we calculate the trajectory reorientation angle, *θ*, which shows how much the brain state velocity vector changes its direction. Hence, a time series for the trajectory reorientation angle is constructed as the brain state evolves during the task (Fig. 1 d). During the task, each working memory trial is marked on this time series and the corresponding temporally aligned reorientation angle for each trial is found (Fig. 1 e, f). For press trials, which are either correct presses (hits) or incorrect presses (false alarms), the reaction time is also measured (Fig. 1 e). In no-press trials, which are either correct rejections or misses, there is no reaction time (Fig. 1 f).

The task consists of six blocks, each containing 30 seconds of a 0-back working memory task accompanied by 30 seconds of a 2-back working memory task (Fig. 1 g). These time periods are also shown as parts of the evolution of the brain state, with colour-matched segments (Fig. 1 c).

In parallel, the brain BOLD time series are subjected to the Hilbert transform to calculate the instantaneous phase of each brain signal at every time point. These phase estimates are then used to derive two components of the velocity vector: *amplitude-induced* and *phase-induced* velocity vectors. Their sum gives the total velocity vector, describing the change in brain state between successive time points (Fig. 1 h). This decomposition is exact rather than approximate, allowing us to distinguish the respective contributions of amplitude and phase dynamics to trajectory reorientation and investigate how these contribute to the dynamics of motor-cognitive interference.

Each trial is classified according to the response made on that trial and the preceding trial, yielding four possible scenarios. Press trials are classified as either *p-press press* trials, when immediately preceded by another press trial (Fig. 1 i), or *pn-press press* trials, when preceded by a no-press trial (Fig. 1 j). Similarly, no-press trials are classified as either *p-press no-press* trials, when immediately preceded by a press trial (Fig. 1 k), or *pn-press no-press* trials, when preceded by another no-press trial (Fig. 1 l).

Using trajectory reorientation to characterise the evolution of brain state dynamics, we first demonstrate that the four possible trial outcomes (hit, false alarm, correct rejection, and miss) are reflected in the distribution of trajectory reorientation. We then examine how this measure can provide insight into the underlying dynamics of motor-cognitive interference during the working memory task.

### 2.2 Behavioural summary of working memory task

Before examining behavioural patterns and brain activity associated with motor-cognitive interference during working memory, we first summarise performance in the 0-back and 2-back working memory tasks in terms of accuracy and reaction time. This provides an overview of task difficulty and general performance in the control and NF1 groups (Fig. 2).

**Figure 2:**
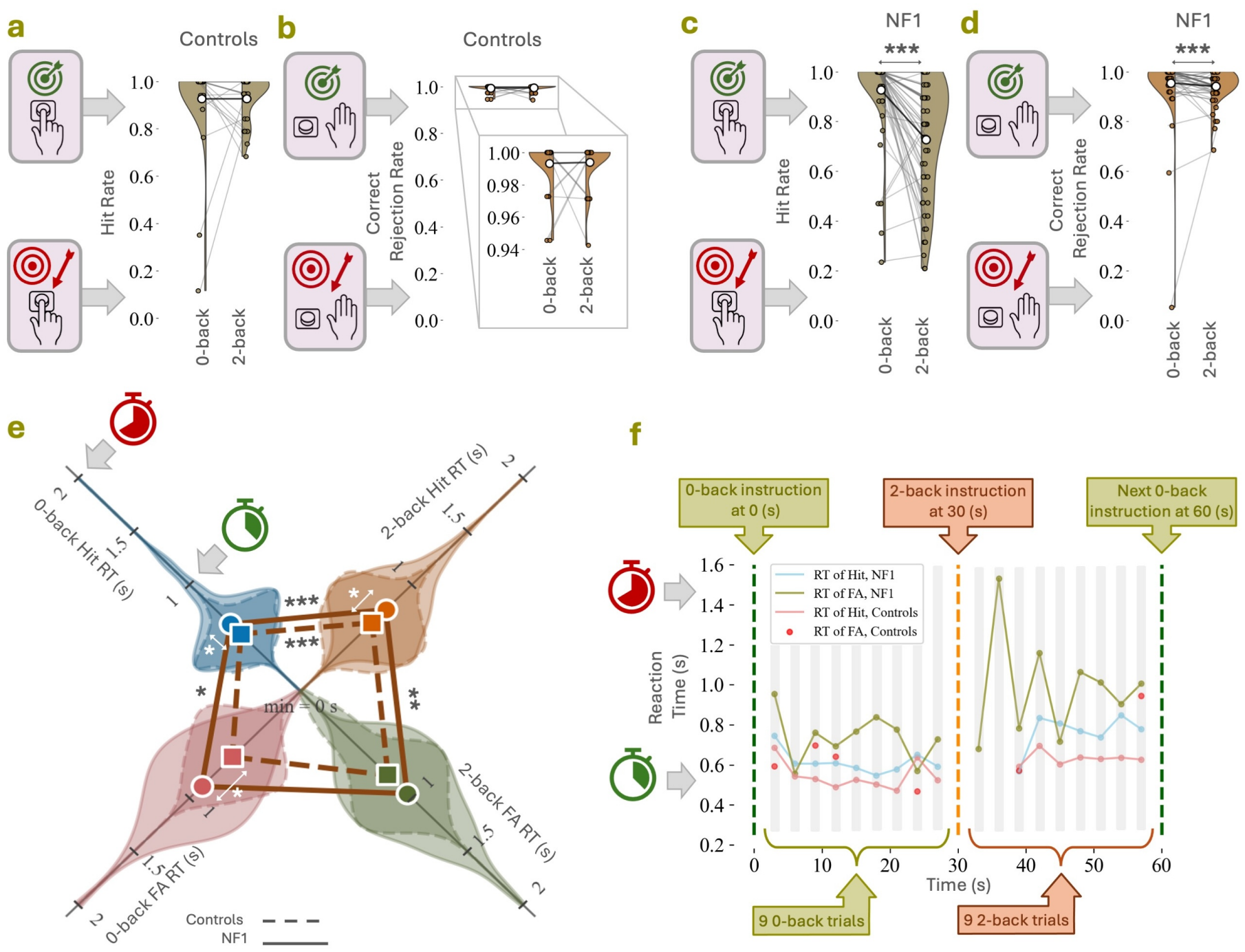
Behavioural performance during 0-back and 2-back working memory tasks in controls and participants with NF1. **a–d,** Hit rate and correct rejection rate in controls (**a, b**) and participants with NF1 (**c, d**). In each panel, the first half-violin distribution represents the 0-back task and the second represents the 2-back task. Hit rate measures accuracy in target trials, whereas correct rejection rate measures accuracy in non-target trials. Neither measure changes meaningfully between tasks in controls. In NF1 participants, hit rate declines by 21% (*p* = 3.5 × 10*^−^*^7^), and correct rejection rate declines by 1% (*p* = 0.0003). **e,** Reaction time (RT) distributions for 2-back hits (top right), 0-back hits (top left), 0-back false alarms (bottom left), and 2-back false alarms (bottom right). Solid and dashed violin plots represent NF1 participants and controls, respectively. Brown quadrangles connect the distribution means, using solid lines for NF1 participants and dashed lines for controls. Between-group differences are significant for 2-back hits (*p* = 0.006), 0-back hits (*p* = 0.008), and 0-back false alarms (*p* = 0.03). In NF1 participants, false alarm RT exceeds hit RT in both 2-back (*p* = 0.003) and 0-back (*p* = 0.01) tasks. 2-back hit RT exceeds 0-back hit RT in both NF1 participants (*p* = 1.9 × 10*^−^*^6^) and controls (*p* = 0.0002). **f,** Mean hit and false alarm RTs by trial position within 0-back and 2-back blocks, averaged over participants and six repeated blocks. Control false alarm RTs are shown as discrete points because few false alarm trials are available. Presses during the first two trials of each 2-back block can only be false alarms; consequently, hit RTs are absent at these positions. The green curve represents false alarm RT in NF1 participants.

Accuracy is characterised by hit rate and correct rejection rate, presented for both groups in Fig. 2 a–d. Hit rate reflects accuracy on target trials, for which a press response is correct, whereas a no-press response constitutes a miss. Conversely, correct rejection rate reflects accuracy on non-target trials, for which a no-press response is correct, whereas a press response constitutes a false alarm. In each panel, the first half-violin distribution represents performance in the 0-back task and the second represents performance in the 2-back task.

The hit rate and correct rejection rate in controls show no meaningful change between the 0-back and 2-back tasks (Fig. 2 a, b). This indicates that increasing task difficulty from 0-back to 2-back does not affect performance accuracy in control participants for either target or non-target stimuli. In contrast, NF1 participants show a significant decline in performance accuracy between the 0-back and 2-back tasks (Fig. 2 c, d). The hit rate in NF1 participants drops by 21% (*p* = 3.5 × 10*^−^*^7^; Fig. 2 c). The correct rejection rate declines by only 1%, but this decline is still strongly significant (*p* = 0.0003; Fig. 2 d). Thus, accuracy for both target and non-target stimuli drops significantly in NF1 participants, but the decline is meaningfully larger for hit rate in target trials.

Fig. 2 e, f present a detailed summary of reaction time results for the two groups and the two tasks. Fig. 2 e presents hit and false alarm reaction times, the two outcomes for which reaction time is available, in both groups and tasks. In each branch of the cross plot, the distribution for NF1 participants, shown as a solid violin plot, is compared with the distribution for control participants, shown as a dashed violin plot. The top-right branch presents 2-back hit reaction time in seconds, the top-left branch presents 0-back hit reaction time, the bottom-left branch presents 0-back false alarm reaction time, and the bottom-right branch presents 2-back false alarm reaction time. Brown quadrangles connect the distribution means, with solid lines for NF1 participants and dashed lines for controls.

The dashed quadrangle lies entirely within the solid quadrangle, indicating that mean reaction time in controls is lower than the corresponding mean reaction time in NF1 participants in all four cases. 2-back hit reaction time is significantly higher in the NF1 group (*p* = 0.006), as are 0-back hit reaction time (*p* = 0.008) and 0-back false alarm reaction time (*p* = 0.03). No meaningful difference is observed for 2-back false alarm reaction time. However, only a limited number of false alarm trials are present in controls, and the absence of significance derives from this limited number of data points.

The cross structure of the plot also allows comparisons between features that share one aspect. For example, 2-back hit reaction time in the top-right branch can be compared with 2-back false alarm reaction time and 0-back hit reaction time in the adjacent branches. In the NF1 group, 2-back false alarm reaction time is higher than 2-back hit reaction time (*p* = 0.003), and 0-back hit reaction time is lower than 2-back hit reaction time (*p* = 1.9 × 10*^−^*^6^). 0-back false alarm reaction time is also higher than 0-back hit reaction time in NF1 participants (*p* = 0.01). The same comparisons in controls yield only one significant result: 0-back hit reaction time is lower than 2-back hit reaction time (*p* = 0.0002). These results indicate that NF1 participants generally have slower reactions in both 0-back and 2-back tasks, for both hits and false alarms. They also indicate that, in all significant comparisons between false alarm and hit reaction times, false alarm reaction time is higher.

We also analysed reaction times according to trial position within each block. Fig. 2 f presents reaction time trends for the four conditions described above: hits and false alarms in controls and NF1 participants. Results are presented for each of the nine 0-back trials and nine 2-back trials, averaged over participants and the six repeated working memory blocks. Consistent with Fig. 2 e, the mean false alarm reaction time curve for NF1 participants is generally the highest curve in both tasks, although it fluctuates across trials. Hit reaction times in NF1 participants and controls show a consistent pattern: the NF1 curve lies above the control curve in almost all nine trials. Because of the very limited number of false alarms in controls, control false alarm reaction times are presented as discrete points rather than a curve.

By definition, presses during the first two trials of each 2-back task can only be false alarms, not hits. Accordingly, only the green curve has values for the first two trials of the 2-back task. Overall, Fig. 2 f shows that the patterns observed in Fig. 2 e are also present when results are examined by trial position within each task block, without averaging over the nine trials, with very few exceptions.

We now investigate the trajectory reorientation measure in each of the four outcome categories before presenting the results for motor-cognitive interference.

### 2.3 Trajectory reorientation differs between specific outcome categories

Using trajectory reorientation as a measure to characterise the dynamical behaviour of the brain state vector during the task, we first show that this measure reveals meaningful differences between the four possible trial outcomes, namely hit, miss, correct rejection, and false alarm, as well as meaningful patterns between 0-back and 2-back tasks. Fig. 3 presents these results. The action and status of the four trial outcomes are schematically presented in Fig. 3 a. Hits and misses are target trials, whereas correct rejections and false alarms are non-target trials. Fig. 3 b schematically illustrates trajectory reorientation, the quantity presented throughout the figure, which measures the change in the direction of the velocity vector as the brain state vector evolves during the task.

**Figure 3:**
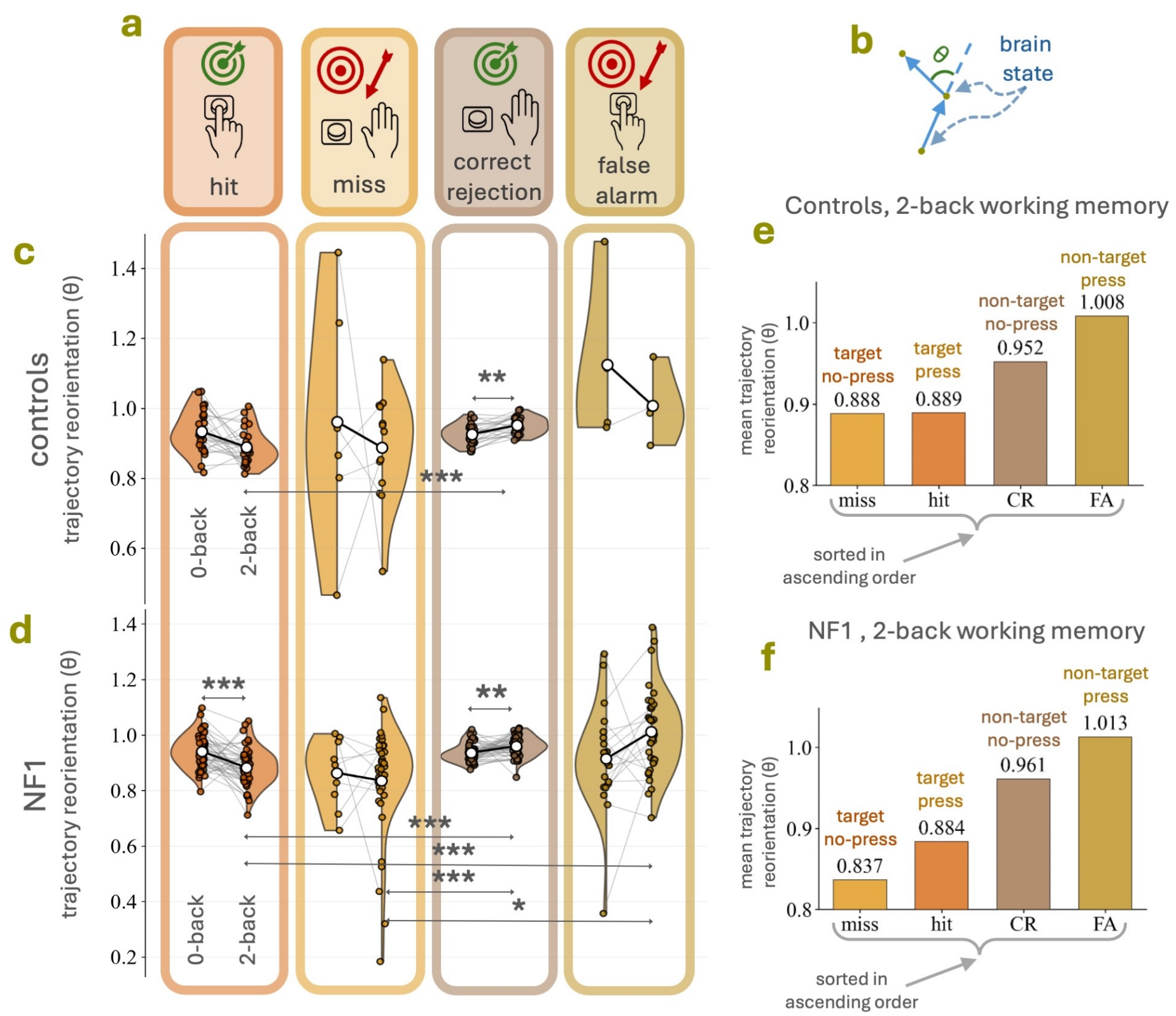
Trajectory reorientation across working memory trial outcomes in controls and adolescents with NF1. **a,** Schematic of the four outcomes: hits and misses in target trials, and correct rejections and false alarms in non-target trials. **b,** Trajectory reorientation, *θ*, measures the change in direction between consecutive velocity vectors as the brain state evolves. **c, d,** Trajectory reorientation across outcomes in 0-back and 2-back tasks for controls (**c**) and participants with neurofibromatosis type 1 (NF1; **d**). Each point represents one participant’s average across trials. Comparisons are made between tasks within each outcome and between outcomes within each task. In controls, trajectory reorientation decreases by 5% in hits (adjusted *p* = 0.056) and increases by 3% in correct rejections (adjusted *p* = 0.003) from 0-back to 2-back. 2-back correct rejections have 7% higher trajectory reorientation than hits (adjusted *p* = 2.4 × 10*^−^*^5^). NF1 participants show corresponding decreases of 6% in hits (adjusted *p* = 1.7 × 10*^−^*^4^) and increases of 3% in correct rejections (adjusted *p* = 0.003). In 2-back NF1 trials, correct rejections and false alarms exceed hits by 9% (adjusted *p* = 4.5 × 10*^−^*^6^) and 15% (adjusted *p* = 1.2 × 10*^−^*^6^), respectively, and exceed misses by 15% (adjusted *p* = 8.1 × 10*^−^*^5^) and 21% (adjusted *p* = 0.01), respectively. **e, f,** Mean trajectory reorientation during 2-back working memory in controls (**e**) and NF1 participants (**f**), ordered from miss to hit to correct rejection to false alarm. Values are shown above the columns. In both groups, target outcomes have lower mean trajectory reorientation than non-target outcomes; within each category, no-press outcomes have lower values than press outcomes.

Fig. 3 c presents the results for the four outcomes in 0-back and 2-back working memory tasks in controls. Each point represents the average across trials for one participant. 0-back and 2-back tasks are compared within each outcome type. Comparisons are also made across all four outcome types within the 0-back task and within the 2-back task, but not between 0-back and 2-back tasks of different outcome types.

Misses and false alarms are relatively uncommon, particularly in controls, who perform better in the task. Consequently, estimates for these outcome categories are based on fewer trials and are potentially less stable. In controls, trajectory reorientation differs between 0-back and 2-back for hits and correct rejections. For hit trials, *θ* decreases by 5% from 0-back to 2-back, although this difference does not reach statistical significance (adjusted *p* = 0.056). In contrast, *θ* increases by 3% in correct rejection trials (adjusted *p* = 0.003). Furthermore, during the 2-back task, trajectory reorientation is 7% higher in correct rejection trials than in hit trials (adjusted *p* = 2.4 × 10*^−^*^5^).

The results for NF1 participants follow a similar pattern, with more pronounced differences between outcome categories (Fig. 3 d). From 0-back to 2-back, trajectory reorientation falls by 6% in hit trials (adjusted *p* = 1.7 × 10*^−^*^4^) and increases by 3% in correct rejection trials (adjusted *p* = 0.003). These changes closely match the percentage changes observed in controls. In the 2-back task, trajectory reorientation in correct rejection trials is 9% higher than in hit trials (adjusted *p* = 4.5 × 10*^−^*^6^), and trajectory reorientation in false alarm trials is 15% higher than in hit trials (adjusted *p* = 1.2 × 10*^−^*^6^). Both correct rejection and false alarm trials have significantly higher trajectory reorientation than miss trials, by 15% (adjusted *p* = 8.1 × 10*^−^*^5^) and 21% (adjusted *p* = 0.01), respectively.

Across both groups, we observe a consistent pattern in the direction of change in trajectory reorientation from 0-back to 2-back, with the exception of the false alarm analysis in controls, which has very few data points. In target trials (hits and misses), trajectory reorientation is lower in the 2-back task than in the 0-back task. In non-target trials (correct rejections and false alarms), trajectory reorientation is higher in 2-back than in 0-back.

The mean trajectory reorientation during the 2-back task also follows the same ordering across the four outcome categories in both groups (Fig. 3 e, f). When ordered by increasing *θ*, the outcomes follow the sequence: miss, hit, correct rejection, and false alarm. The corresponding mean values are presented above each column for controls (Fig. 3 e) and NF1 participants (Fig. 3 f). This pattern is more pronounced in the NF1 group, whereas the difference between misses and hits is less marked in controls.

Importantly, this ordering reflects two underlying classifications of the trial outcomes. First, hits and misses are target trials, whereas correct rejections and false alarms are non-target trials. Second, within each category, the outcomes progress from no-press to press responses: miss to hit for target trials, and correct rejection to false alarm for non-target trials. Thus, during the 2-back task, mean trajectory reorientation is lower for target than non-target trials and, within each category, lower for no-press than press responses. This ordering is observed in both controls and NF1 participants.

Having established that trajectory reorientation differentiates between working memory trial outcomes and reflects systematic patterns associated with both stimulus category and motor response, we now turn to the central question of the study: how motor responses influence subsequent working memory performance. We first examine the behavioural patterns associated with post-motor response scenarios and then investigate how trajectory reorientation provides insight into the underlying brain dynamics associated with these patterns.

### 2.4 Behavioural evidence for post-response modulation

Having established that trajectory reorientation differentiates between working memory outcome types, we now examine the behavioural effects of motor-cognitive interference. A comprehensive comparison is presented in Fig. 4. Both statistically significant and non-significant results are shown to provide a complete picture of the behavioural patterns across conditions.

**Figure 4:**
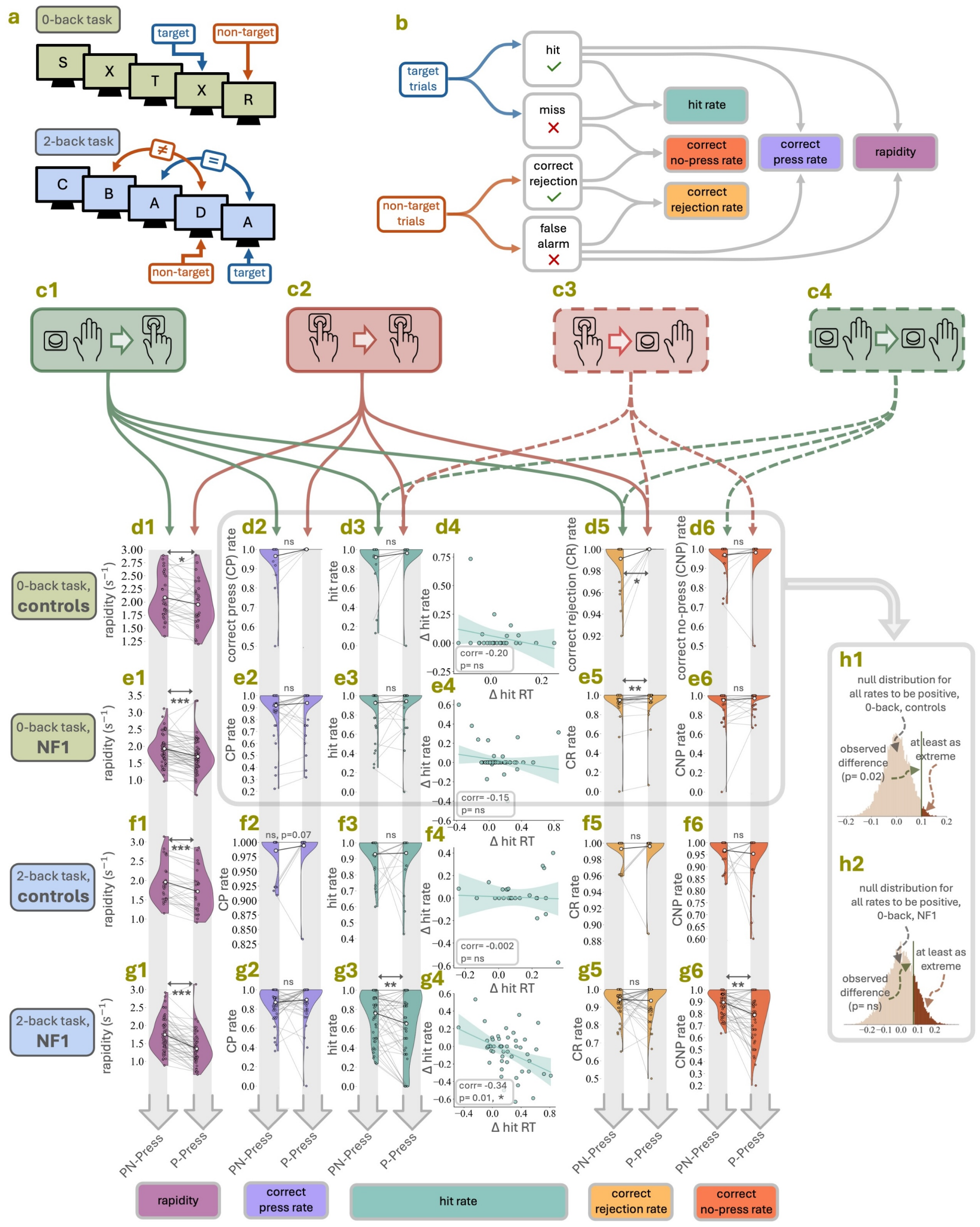
Behavioural effects of the preceding motor response on working memory performance. **a,** Target and non-target trials in 0-back and 2-back tasks. **b,** Five behavioural measures: hit rate, hits/(hits + misses); correct rejection (CR) rate, correct rejections/(correct rejections + false alarms); correct press (CP) rate, hits/(hits + false alarms); correct no-press (CNP) rate, correct rejections/(misses + correct rejections); and rapidity, 1/RT, where RT is reaction time in seconds for hits and false alarms combined. **c1–c4,** Motor-response scenarios. Green and red indicate preceding no-press and press trials, respectively; solid and dashed borders indicate current press and no-press trials. Matching arrows identify the categories contributing to each half-violin. **d1–g6,** Post-no-press versus post-press comparisons, arranged by row: 0-back controls (**d**), 0-back neurofibromatosis type 1 (NF1) participants (**e**), 2-back controls (**f**), and 2-back NF1 participants (**g**). Paired points represent individual participants. **d1, e1, f1, g1,** Post-press rapidity decreases by 6%, 12%, 12%, and 22%, respectively (*p* = 0.01, 2.3 × 10*^−^*^5^, 8.2 × 10*^−^*^5^, and 4.2 × 10*^−^*^7^). **d2, d3, d5, d6, e2, e3, e5, e6,** All four accuracy-related rates increase in 0-back. CR rate increases significantly by 1% in controls (*p* = 0.04) and 2% in NF1 (*p* = 0.004). **f2, f3, f5, f6, g2, g3, g5, g6,** 2-back accuracy-related rates. Controls show no significant changes (CP rate: *p* = 0.07). NF1 participants show reductions of 14% in hit rate (*p* = 0.004) and 11% in CNP rate (*p* = 0.0009), without significant CP or CR changes. **d4, e4, f4, g4,** Correlations between post-press changes in hit rate and hit RT. Only 2-back NF1 participants show a significant correlation (Pearson’s *r* = *–*0.34, *p* = 0.01). **h1, h2,** Null distributions from 10,000 shuffling realisations assessing simultaneous positive changes in all four 0-back accuracy-related rates while accounting for their dependence. The observed pattern is significant in controls (*p* = 0.02; **h1**) but not NF1 participants (*p* = 0.19; **h2**).

Fig. 4 a illustrates the basic structure of 0-back and 2-back tasks for target and non-target trials. To investigate the effects of preceding motor responses on subsequent working memory performance, we define five behavioural measures, illustrated in Fig. 4 b. These comprise four accuracy-related measures and one measure of reaction speed, allowing us to examine performance from both stimulus-based and motor-response-based perspectives.

Two classic measures are hit rate and correct rejection rate, defined respectively as the ratio of hits to hits plus misses, and the ratio of correct rejections to correct rejections plus false alarms. Hit rate measures accuracy in target trials, whereas correct rejection rate measures accuracy in non-target trials. We additionally define correct no-press rate as the ratio of correct rejections to misses plus correct rejections, and correct press rate as the ratio of hits to hits plus false alarms. These two measures characterise accuracy conditional on the motor response: correct no-press rate measures the proportion of no-press responses that are correct, whereas correct press rate measures the proportion of press responses that are correct.

Finally, reaction time is calculated across press responses (hits and false alarms), which leads to the definition of rapidity as its reciprocal 1/reaction time, measured in s*^−^*^1^, or hertz. Although rapidity and reaction time qualitatively measure the same effect, rapidity may be more sensitive to subtle changes in behavioural patterns in certain tasks. The colours assigned to these five measures (four accuracy-related rates and rapidity), are consistent with those used in the violin plots and are also shown beneath the figure for reference.

Fig. 4 c1–c4 presents the four trial scenarios classified according to the motor responses in the current and preceding trials, regardless of whether the trials are target or non-target. These scenarios are also linked to the five behavioural measures defined above to study motor-cognitive interference. The two green boxes (Fig. 4 c1 and c4) represent trials following a no-press trial, and the two red boxes (Fig. 4 c2 and c3) represent trials following a press trial. Boxes with solid borders (Fig. 4 c1 and c2) represent press trials, whereas boxes with dashed borders (Fig. 4 c3 and c4) represent no-press trials. Arrows extending from the boxes match their respective boxes in colour and style, indicating which scenarios are represented by each half-violin plot in Fig. 4 d1–g6.

Fig. 4 c also illustrates how the different trial outcomes contribute to each of the four accuracy-related rates. As shown in Fig. 4 b, hit rate and correct rejection rate include both press and no-press trials. Accordingly, each half-violin distribution in the hit rate panels (Fig. 4 d3, e3, f3, g3) and correct rejection rate (Fig. 4 d5, e5, f5, g5), receives two arrows. For the first half-violin, one solid arrow and one dashed arrow represent press and no-press trials, respectively, both preceded by a no-press trial. The second half-violin similarly receives two arrows, both red, representing the corresponding trial categories preceded by a press response, Fig. 4 c. These are coloured red, indicating that both categories are post-press trials. In contrast, each half-violin in the rapidity, correct press rate, and correct no-press rate columns receives input through only one arrow. This reflects the fact that rapidity and correct press rate receive input only from press trials, whereas correct no-press rate receives input only from no-press trials (Fig. 4 b).

With the motor scenarios and five measures defined, we present the behavioural results in four rows: 0-back working memory in controls, 0-back working memory in NF1 participants, 2-back working memory in controls, and 2-back working memory in NF1 participants. The corresponding category is named beneath each column of half-violin plots, matching the arrows extending from the boxes in Fig. 4 c.

The most consistent behavioural effect is a reduction in rapidity following a preceding press response (Fig. 4 d1, e1, f1, g1). In the 0-back task, rapidity drops by 6% in controls (*p* = 0.01; Fig. 4 d1) and by 12% in NF1 participants (*p* = 2.3 × 10*^−^*^5^; Fig. 4 e1). In the 2-back task, rapidity drops by 12% in controls (*p* = 8.2 × 10*^−^*^5^; Fig. 4 f1) and by 22% in NF1 participants (*p* = 4.2 × 10*^−^*^7^; Fig. 4 g1). Thus, the relative reduction approximately doubles both from controls to NF1 participants and from 0-back to 2-back. Since the majority of press responses are hits rather than false alarms, this effect primarily reflects post-press slowing following successful target detection, although the measure includes both hits and false alarms.

For accuracy-related rates in the 0-back task, correct rejection rate improves in post-press trials by 1% in controls (*p* = 0.04; Fig. 4 d5) and by 2% in NF1 participants (*p* = 0.004; Fig. 4 e5). All four rates, namely correct press (CP) rate, hit rate, correct rejection (CR) rate, and correct no-press (CNP) rate, show positive changes in both groups during the 0-back task. To examine how likely the simultaneous positive changes in all four rates were to occur by chance in controls and NF1 participants, we constructed null distributions using 10,000 shuffling realisations and compared the observed values with these distributions. This approach accounts for the dependence between the four rates, which means that their individual probabilities of being positive cannot be multiplied under an assumption of independence. The resulting null-distribution-based *p*-value are 0.02 for controls and 0.19 for NF1 participants (Fig. 4 h1 and h2, respectively). Thus, the simultaneous positive changes in all four rates were significant in controls but did not reach the significance threshold in NF1 participants.

One possible explanation for the improvements in accuracy-related rates is that a preceding motor response may temporarily redirect participants’ attention towards the task. In addition, the relatively low cognitive demands of the 0-back task may make performance less susceptible to interference from the preceding motor response. The accompanying reduction in rapidity (Fig. 4 d1, e1) may also contribute: participants may take longer to respond while remaining within the designated response interval, potentially allowing more time for processing and improving response accuracy without resulting in missed responses.

In the 2-back task, controls show a 1% improvement in correct press rate, with a *p*-value close to significance (*p* = 0.07; Fig. 4 f2), and no meaningful change in hit rate, CR rate, or CNP rate (Fig. 4 f3, f5, f6). In the following section, we examine how trajectory reorientation may help to explain the observed behavioural patterns, including the absence of statistically significant changes in these three measures.

In contrast, NF1 participants show a 14% reduction in hit rate (*p* = 0.004; Fig. 4 g3) and an 11% reduction in correct no-press rate (*p* = 0.0009; Fig. 4 g6). No statistically significant changes are detected in correct press rate or correct rejection rate in the 2-back task. In the following section, we investigate how trajectory reorientation may elucidate these results.

Fig. 4 d4, e4, f4, g4 examines the relationship between changes in hit rate and changes in hit reaction time following a preceding press response. No statistically significant correlations are observed in controls or NF1 participants during the 0-back task, or in controls during the 2-back task (Fig. 4 d4, e4, f4). However, in NF1 participants during the 2-back task, there is a significant negative correlation between the change in hit rate and the change in hit reaction time (*p* = 0.01, Pearson’s *r* = *–*0.34; Fig. 4 g4). This suggests that participants who exhibit greater increases in reaction time following a preceding press response also tend to exhibit greater reductions in hit rate. One possible explanation is that the additional time taken to respond increases the likelihood of missing the designated response interval. The correlation coefficients in Fig. 4 d4, e4, f4 are also negative, although they do not reach statistical significance, consistent with this explanation and with Fig. 4 g4.

Having established the behavioural evidence for post-motor modulation of working memory performance, we now examine changes in trajectory reorientation across the corresponding trial categories.

Overall, these behavioural findings indicate that a preceding motor response is associated with altered performance on the subsequent working-memory trial. The behavioural consequences varied according to task demand and participant group. During the 0-back task, post-response slowing was accompanied by generally improved accuracy. During the 2-back task, post-response slowing was accompanied by reduced hit rate and correct no-press rate in NF1 participants. In controls, correct press rate showed a small, non-significant increase, while no statistically significant changes were detected in the other accuracy-related measures.

We next investigated whether these behavioural effects were accompanied by corresponding changes in the geometry of whole-brain activity, as indexed by trajectory reorientation and how this measure can shed light on the underlying mechanics of motor-cognitive interference in working memory.

### 2.5 Brain-state trajectory reorientation changes after motor responses in 2-back working memory task

To investigate which dynamical features of the evolving brain state trajectory may contribute to post-motor modulation of accuracy and reaction time during the working memory task, we compare trials following a press with trials following a no-press. We make this comparison separately for current press and no-press trials, for the 0-back and 2-back tasks, and for controls and NF1 participants. Fig. 5 shows the 2-back results. Fig. 5 a illustrates how to interpret the violin plots: the upper parts correspond to larger trajectory reorientation angles, measured in radians, whereas the lower parts correspond to the brain state velocity vector continuing in approximately the same direction as in the preceding step. Fig. 5 b shows how the trial categories map onto the columns of half-violin plots below.

**Figure 5:**
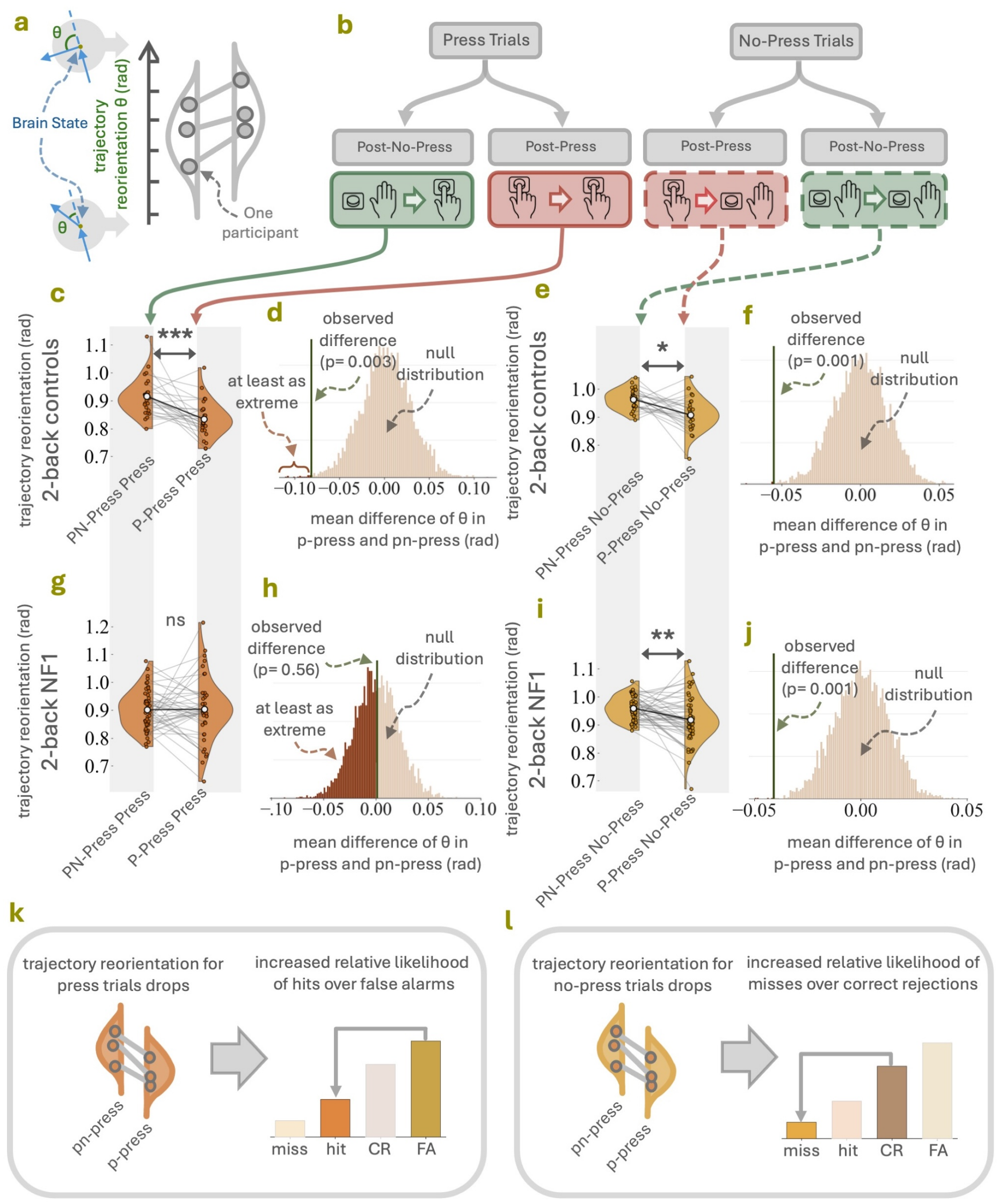
Post-press changes in trajectory reorientation and their proposed relationship to working memory accuracy. **a,** Trajectory reorientation, *θ*, is measured in radians. Higher values in the violin plots indicate a larger change in the direction of the brain state velocity vector; lower values indicate that the vector continues in approximately the same direction. **b,** Trials are classified by the motor responses in the current and immediately preceding trials. The half-violin plots compare trials following a no-press with trials following a press, separately for current press and no-press trials. **c–j,** Trajectory reorientation during the 2-back task in neurotypical controls (**c–f**) and participants with neurofibromatosis type 1 (NF1; **g–j**). In controls, mean trajectory reorientation following a press decreases by 9% in press trials (adjusted *p* = 0.0002; **c**) and by 6% in no-press trials (adjusted *p* = 0.008; **e**). In NF1 participants, there is no significant change in press trials (**g**), whereas mean trajectory reorientation decreases by 4% in no-press trials (adjusted *p* = 0.004; **i**). The corresponding null distributions (**d, f, h, j**) are generated by shuffling trial outcome labels 5,000 times. The solid vertical line marks the observed difference in means; values at or to its left represent differences at least as extreme in the direction of a decrease. In NF1 press trials, the observed difference lies near the centre of the null distribution (**h**). **k, l,** Proposed framework linking trajectory reorientation to accuracy. In press trials (**k**), the post-press drop in controls is hypothesised to increase the relative likelihood of hits over false alarms; no corresponding drop is observed in NF1 participants. In no-press trials (**l**), the post-press drop in both groups is hypothesised to increase the relative likelihood of misses over correct rejections.

During the 0-back task, we observe no meaningful difference in trajectory reorientation between trials preceded by a press and those preceded by a no-press response in either controls or NF1 participants. In contrast, differences are observed during the 2-back task. This pattern suggests that the association between a preceding motor response and subsequent trajectory reorientation depends on task demand, rather than on the preceding motor response alone and that trajectory reorientation of cortical activity is sensitive to the interplay between motor action and working memory load.

In controls performing the 2-back task, mean trajectory reorientation is 9% lower in *p-press press* trials than in *pn-press press* trials (adjusted *p* = 0.0002 for the relative change; Fig. 5 c). To assess whether a drop of this magnitude could occur by chance, we shuffle the trial outcome labels (hit, miss, correct rejection, and false alarm), thereby changing the pattern of press and no-press trials in the behavioural time series. We repeat the shuffling 5,000 times to generate the null distribution of differences between the two conditions (Fig. 5 d). The solid vertical line marks the observed difference between the means of the two half-violin distributions. Shuffled differences at or to the left of this line represent drops at least as large as the observed drop. Dividing the number of such cases by the number of shuffles gives a shuffling *p*-value of 0.003.

In NF1 participants performing the 2-back task, we observe no meaningful difference in trajectory reorientation between *p-press press* and *pn-press press* trials (Fig. 5 g). The observed difference lies near the peak at the centre of the null distribution, with shuffled differences approximately equally likely to fall above or below it (Fig. 5 h). This is consistent with the non-significant result in Fig. 5 g.

For no-press trials during the 2-back task, mean trajectory reorientation in controls is 6% lower in *p-press no-press* trials than in *pn-press no-press* trials (adjusted *p* = 0.008; Fig. 5 e). The same shuffling test gives *p* = 0.001 (Fig. 5 f). In NF1 participants, the corresponding drop is 4% (adjusted *p* = 0.004; Fig. 5 i), with a shuffling *p*-value of 0.001 (Fig. 5 j).

Together, these findings identify a group-dependent pattern of post-response trajectory reorientation during the 2-back task. In controls, reorientation is reduced following a press response on both subsequent press and no-press trials. In NF1 participants, this reduction is detected on subsequent no-press trials, but not on subsequent press trials.

### 2.6 Mechanistic framework for post-motor modulation of accuracy in 2-back working memory

Building on these findings, we propose an explanatory framework linking changes in trajectory reorientation to the observed changes in accuracy-related rates during the 2-back task (Fig. 5 k, l). The left side of Fig. 5 k schematically illustrates the reduction in trajectory reorientation for press trials in controls (Fig. 5 c, d) and the absence of this effect in NF1 participants (Fig. 5 g).

In both groups, mean trajectory reorientation increases across outcomes in the order miss, hit, correct rejection, and false alarm (Fig. 3 e, f). Thus, among current press trials, lower trajectory reorientation is associated with hits rather than false alarms. We therefore hypothesise that the reduction in trajectory reorientation following a preceding press in controls may be associated with a shift in the distribution of press outcomes towards hits relative to false alarms.

For no-press trials, trajectory reorientation is reduced following a preceding press in both controls and NF1 participants (Fig. 5 e, i), as shown schematically on the left side of Fig. 5 l. Among no-press trials, lower trajectory reorientation is more compatible with a miss than with a correct rejection. We therefore hypothesise that this drop increases the relative likelihood of misses over correct rejections.

This framework offers an interpretation of the accuracy-related changes observed during the 2-back task (Fig. 4 f2, g3, g6). In controls, correct press rate is the proportion of hits among all press responses, hits/(hits+false alarms). An increase in the relative likelihood of hits over false alarms should therefore increase correct press rate, consistent with the near-significant increase in Fig. 4 f2.

In NF1 participants, trajectory reorientation is reduced in no-press trials but not in press trials. The proposed mechanism therefore predicts an increase in the relative likelihood of misses over correct rejections (Fig. 5 l), without a corresponding increase in the relative likelihood of hits over false alarms (Fig. 5 k). Because hit rate is defined as hits/(hits + misses), an increase in misses without an increase in hits would lower hit rate, consistent with the observed 14% drop (Fig. 4 g3). An increase in misses relative to correct rejections would also lower correct no-press rate, consistent with the observed 11% drop (Fig. 4 g6). The observed reduction in hit rate (Fig. 4 g3) is also compatible with an increase in misses, but cannot be directly inferred from the relative distribution of misses and correct rejections alone. It may reflect an additional change in the balance between hits and misses that requires further investigation.

The framework also offers a possible explanation for the absence of significant changes in hit rate and correct rejection rate in controls. In this group, trajectory reorientation is reduced on both subsequent press and no-press trials. The associated shifts in outcome distributions could therefore affect both the hit–false alarm balance and the miss–correct rejection balance. However, the net effect on hit rate and correct rejection rate will depend on the relative magnitude of these changes, and cannot be assumed to cancel out. The absence of statistically significant changes in these measures may reflect the combined effects of the two patterns, although this interpretation requires further investigation.

The proposed framework does not, however, explain every result in the 2-back task. Correct no-press rate in controls (Fig. 4 f6) and correct rejection rate and correct press rate in NF1 participants (Fig. 4 g5, g2), do not show statistically significant changes. These outcomes may reflect variability in the data, the limited number of observations in some trial categories, or additional factors contributing to motor-cognitive interference that are not captured by trajectory reorientation alone.

### 2.7 The role of phase, amplitude and synchrony in trajectory reorientation

Although the preceding analyses have established associations between trajectory reorientation and post-motor modulation of working memory performance, and have motivated a framework for interpreting these effects, they do not yet identify which features of the BOLD signals contribute to trajectory reorientation. In particular, we have not distinguished the contributions of changes in signal amplitude and phase. To investigate this, we decompose the brain-state velocity vector exactly into two components: the phase-induced velocity vector and the amplitude-induced velocity vector. Their sum gives the full velocity vector connecting two adjacent brain states in state space. Fig. 6 presents this decomposition and the corresponding results.

**Figure 6:**
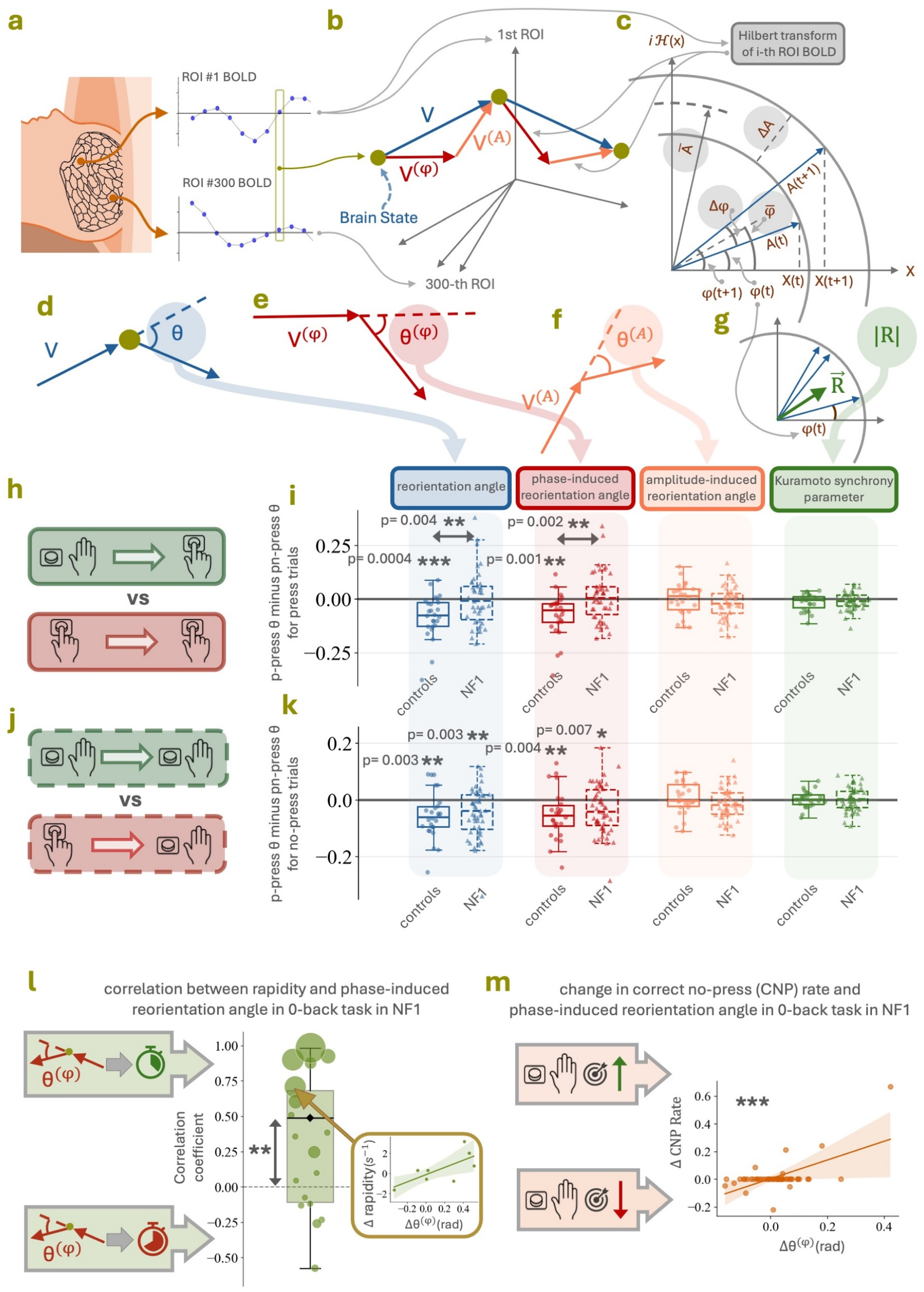
Phase-induced reorientation of the brain state velocity vector and post-motor modulation of working memory performance. **a, b,** Regional blood-oxygen-level-dependent (BOLD) signals define the brain state trajectory. The velocity vector connecting successive brain states (blue) is the exact sum of the phase-induced (red) and amplitude-induced (orange) velocity vectors. **c,** Each BOLD signal *X* and its Hilbert transform *Y* = *H*[*X*] define a vector in the complex plane. Changes in amplitude and phase (Δ*A*, Δ*ϕ*) and their mean values (*A̅*, *ϕ̅*) between successive time points determine the two velocity components. **d–g,** Colours identify the four measures: trajectory reorientation angle *θ* (**d**), phase-induced reorientation angle *θ*^(^*^ϕ^*^)^ (**e**), amplitude-induced reorientation angle *θ*^(^*^A^*^)^ (**f**), and Kuramoto synchrony parameter *|R|* (**g**). The latter is the magnitude of the mean of unit vectors representing the instantaneous BOLD phases. **h–k,** 2-back comparisons for press trials (**h, i**) and no-press trials (**j, k**). Differences are calculated as post-press minus post-no-press; each pair shows controls first and participants with neurofibromatosis type 1 (NF1) second. Phase-induced reorientation reproduces the post-press pattern in *θ*, whereas amplitude-induced reorientation and Kuramoto synchrony show no corresponding pattern. Differences in reorientation angle are expressed in radians. Differences in Kuramoto synchrony are dimensionless. **l,** Changes in rapidity and phase-induced reorientation during 0-back press trials in NF1 participants. Each scatter point represents a press trial; each circle in the box plot represents one participant’s Pearson correlation. The precision-weighted mean correlation obtained using the Fisher transform is *r* = 0.49 (confidence interval: 0.34–0.61; *p* = 0.004). **m,** Across NF1 participants, the post-press change in correct no-press rate correlates positively with the change in phase-induced reorientation during 0-back no-press trials (Pearson’s *r* = 0.61, *p* = 2.2 × 10*^−^*^6^). Most participants have a correct no-press rate of 100% in both preceding-response conditions. Among the ten participants whose rate changes, *r* = 0.84 (*p* = 0.002).

Fig. 6 a, b shows how the BOLD signals construct the brain state space and how the velocity vector, shown in blue, connects the brain state at one time point to the brain state at the next. We apply the Hilbert transform to each BOLD signal shown in Fig. 6 a. For a signal *X*, its Hilbert transform, *Y* = *H*[*X*], provides the imaginary component of the corresponding complex vector (Fig. 6 c). As the signal evolves between two successive time points, both the amplitude and the phase of this vector change. We denote the difference in amplitude by Δ*A*, the difference in phase by Δ*ϕ*, the mean amplitude by *A̅*, and the mean phase by *ϕ̅*. From these four quantities, we construct the phase-induced and amplitude-induced components of the velocity vector using the equations given in the Methods section on velocity vector decomposition. These components are shown as the red and orange vectors, respectively, in Fig. 6 b.

The Hilbert transform also allows us to calculate instantaneous phase synchrony using the Kuramoto order parameter. At each time point, we represent each signal in the Kuramoto complex plane by a vector with unit amplitude and the instantaneous phase obtained from the Hilbert transform. The mean of these vectors is the vector *R*, whose magnitude, *|R|*, gives the Kuramoto order parameter and quantifies the degree of phase alignment across signals.

We therefore compare four quantities: the trajectory reorientation angle, *θ*; the reorientation angle of the phase-induced velocity vector, *θ*^(*ϕ*)^; the reorientation angle of the amplitude-induced velocity vector, *θ*^(^*^A^*^)^; and the Kuramoto order parameter, *|R|*. Fig. 6 d, e, f, g presents these quantities in this order. The colours identify the corresponding measures in the scatter plots below.

The behavioural comparisons correspond to the four trial categories in Fig. 5 b. For press trials (Fig. 6 h, i), we subtract the value of each measure in *pn-press press* trials from its value in *p-press press* trials. For *θ*, this represents the difference in trajectory reorientation in radians. In each pair of plots in Fig. 6 i, the first shows controls and the second shows NF1 participants. The patterns observed in *θ* are also present in *θ*^(*ϕ*)^, whereas no corresponding pattern is observed in either *θ*^(^*^A^*^)^ or *|R|*. The same holds for no-press trials (Fig. 6 k): the pattern in trajectory reorientation is reproduced in phase-induced reorientation and is absent from both amplitude-induced reorientation and Kuramoto synchrony.

These observations lead to two conclusions. First, the phase-induced term drives the contribution of trajectory reorientation to motor-cognitive interference. Both the phase-induced and amplitude-induced terms contribute to changes in the direction of the velocity vector, but only phase-induced reorientation reproduces the changes observed in this cognitive framework. Second, the Kuramoto order parameter does not capture the phase-related changes associated with post-motor modulation. In signal processing generally, and in the study of brain signals in particular, the Kuramoto order parameter measures how closely the phases of signals align. Comparing the second and fourth columns in Fig. 6 i, k shows that this phase alignment does not reproduce the pattern of post-motor modulation. Instead, the phases of the signals contribute to motor-cognitive interference through changes in the direction of the brain state velocity vector and, hence, in the direction of the brain state trajectory.

Fig. 6 l, m provides further evidence for an association between phase-induced reorientation and behavioural changes following a motor response. For NF1 participants performing the 0-back task, Fig. 6 l shows the correlation between the change in rapidity and the change in phase-induced reorientation angle when comparing *p-press press* with *pn-press press* trials. Each point in the scatter plot with the regression line represents a press trial. Each circle in the box plot represents the Pearson correlation calculated from the trials of one participant. The two boxes annotate the correlation axis: the upper box indicates that a higher phase-induced reorientation angle is associated with higher rapidity, whereas the lower box indicates that a higher angle is associated with lower rapidity, or slowing. To obtain the mean correlation, we applied the Fisher transform, weighted each transformed correlation by its precision, and transformed the mean back to the correlation scale. The mean correlation was positive (*r* = 0.49, confidence interval: 0.34 to 0.61, *p* = 0.004).

The framework presented in Fig. 5 provides a possible interpretation of the overall relationship between trajectory reorientation and accuracy-related measures. Fig. 6 l provides complementary evidence at the individual level for rapidity. Although NF1 participants generally slowed down on press trials following a press during the 0-back task, the within-participant correlations reveal a different aspect of this relationship: participants who showed greater increases in phase-induced reorientation following a preceding press also tended to show greater increases in rapidity. This positive association was not observed in controls during the 0-back task or in either group during the 2-back task. These differences may reflect variation in the relationship between trajectory reorientation and response speed across groups and task demands, although further investigation would be needed to establish whether this relationship is specific to the NF1 0-back condition.

In NF1 participants performing the 0-back task, the change in correct no-press rate was also positively correlated with the change in phase-induced reorientation angle (Fig. 6 m). Positive values on the vertical axis indicate a higher correct no-press rate on no-press trials following a press than on those following a no-press. Across participants, the Pearson correlation was *r* = 0.61 (*p* = 2.2 × 10*^−^*^6^). Most participants showed no change in correct no-press rate, with perfect performance in both conditions. When participants with no change in correct no-press rate were excluded, the correlation among the remaining ten participants was *r* = 0.84 (*p* = 0.002).

Given the similar patterns observed for the full trajectory reorientation angle and the phase-induced reorientation angle in Fig. 6 i, k, we expected similar correlations for the full angle in the analyses corresponding to Fig. 6 l, m. This was the case. For rapidity, the precision-weighted mean correlation obtained using the Fisher transform was *r* = 0.47 (confidence interval: 0.32 to 0.59, *p* = 0.007). For correct no-press rate, the Pearson correlation was *r* = 0.59 (*p* = 6.2 × 10*^−^*^6^).

Together, the results in Fig. 6 indicate that the phase-induced component of the velocity vector, and specifically the change in its direction, captures the post-motor modulation of trajectory reorientation observed during the working memory task. This relationship is not reproduced by the amplitude-induced component or by the Kuramoto order parameter. The findings therefore suggest that changes in the direction of the brain-state trajectory provide information about phase-related dynamics that is not captured by a measure of overall phase synchrony alone.

## 3 Discussion

### Behavioural aspects of post-response modulation of working memory

The behavioural findings in post-motor response modulation show consistent slowing on trials following a press in both participant groups during both the 0-back and 2-back tasks. The magnitude of this effect appears to increase with the cognitive demand of the task. The effects on accuracy, however, are more heterogeneous. In the 0-back task, both groups show significant improvement in correct rejection rate accompanied by modest improvements in all other accuracy-related rates. In the 2-back task, accuracy deteriorates substantially in the NF1 group, whereas controls show no significant change. These findings suggest that the behavioural consequences of a preceding motor response cannot be characterised solely as facilitation or interference. Instead, they reflect a demand-dependent interaction between motor response history, task demand, and participant group.

The post-press slowing observed in both tasks and both participant groups is conceptually distinct from the extensively studied phenomenon of post-error slowing [60]. Post-error slowing is defined by an error on the preceding trial, whereas post-press slowing in our study is defined by the preceding motor response, irrespective of its correctness. In the 0-back task, where accuracy was high, most presses were hits and only a small proportion were false alarms. Thus, the slowing we observe is predominantly associated with preceding correct responses, rather than with errors.

Previous studies have shown that stimulus repetition can facilitate or impair subsequent performance. In a go/no-go task, Thomas et al. [42] observed a nonlinear relationship between the number of preceding go trials and reaction time: repeated go stimuli initially facilitated responses, but this pattern reversed in longer sequences. The go/no-go and 0-back tasks are similar in that participants press a button in response to a target and withhold their response otherwise. However, the stimuli requiring a response to be withheld differ between the paradigms. In a go/no-go task with a single no-go stimulus, this stimulus is repeated across consecutive no-go trials, whereas in our 0-back task, several different stimuli require participants to withhold a response. Behavioural patterns observed in the former therefore cannot be translated directly to the latter. Furthermore, because consecutive correct presses also involved repetition of the letter X, the separate contribution of stimulus repetition to the observed post-press effects remains unresolved. Another related example comes from visual working memory of oriented gratings, where participants’ orientation reports were biased towards the orientation from the preceding trial [61].

Repeating a response can also impose a cost when relevant stimulus features change between trials [62] or when the same response produces a different outcome after a task switch [63]. By contrast, in a paradigm combining task switching with go/no-go conditions, participants responded faster after go trials than after no-go trials [45]. Together, these findings show that the effect of a preceding motor response on subsequent performance depends on the task context and has no universal direction. This highlights the need to investigate motor-cognitive interactions within the specific context of working memory, rather than assuming that effects observed in other paradigms will generalise directly.

During the 0-back task, correct rejection rates improved significantly in both groups following a press, while hit rate, correct press rate, and correct no-press rate also showed modest improvements. The simultaneous increases in hit rate and correct rejection rates are noteworthy because a simple increase in the tendency to press could improve hit rate at the cost of correct rejection rate. The observed pattern is therefore consistent with improved task performance rather than simply a change in response bias. The accompanying slowing may allow additional processing time or attentional resources to be allocated to the subsequent trial. Because the task is relatively undemanding, this additional processing time may remain within the response window without increasing the likelihood of a missed response. These explanations remain speculative, however, and would require further investigation.

Previous studies provide evidence that motor responses influence subsequent trials. For example, a stronger intertrial priming has been reported following go trials than following no-go trials [44]. In contrast, it has been shown that motor preparatory activity modulates visual discrimination in the opposite direction [64]. These context-dependent findings do not establish a general direction for the effect observed here as post-press enhancement of 0-back accuracy. Our findings should therefore be interpreted primarily in the context of the low-demand 0-back task, and any generalisation should be made with caution.

Increasing working memory load changes the direction of accuracy modulation following a motor response. In contrast to the modest improvements in 0-back post-press trials, NF1 participants showed a 14% reduction in hit rate and an 11% reduction in correct no-press rate during the 2-back task, with no significant changes in correct rejection or correct press rates. Controls showed no significant changes in any accuracy-related measures, although correct press rate showed a small positive change that approached statistical significance. In NF1 participants, the reduction in hit rate alongside an unchanged correct rejection rate suggests that the post-press effect may be more pronounced for target detection than for responding to non-targets. However, the absence of a significant change in correct rejection rate does not establish that non-target processing is unaffected. The observed pattern also differs from findings such as those of [46], in which familiarity-induced interference was associated with changes in reaction time and accuracy on subsequent trials. This suggests that the effects observed here may involve additional processes related to working memory demand and the preceding motor response.

In NF1 participants performing the 2-back task, the negative association between post-press changes in hit reaction time and hit rate (*r* = *–*0.34, *p* = 0.01) indicates that participants with greater post-press slowing tend to show larger deteriorations in target detection. One possible explanation is that increased processing demands delay responses beyond the available response window, resulting in a miss. This interpretation is consistent with the absence of deterioration in correct rejection rate and with the decline in correct no-press rate arising from an increased number of misses. Although behavioural observations alone cannot provide a complete explanation without considering the underlying dynamics of brain activity, the opposite directions of accuracy modulation in the 2-back and 0-back tasks suggest that working memory load alters the consequences of motor response history and that reduced readiness to act is one possible contributor to the load-dependent slowing and hit rate deterioration observed here [65].

### Trajectory reorientation, trajectory direction and the rotation of memory representations

Using the mathematical concept of trajectory reorientation, we showed that this measure can distinguish between the four trial-level outcomes of the working memory task, namely miss, hit, correct rejection, and false alarm, with a hierarchy in their mean values. This hierarchy was particularly evident during the 2-back task, where trajectory reorientation was generally lower for target responses than for non-target responses. We also showed that trajectory reorientation is significantly reduced following a motor response in the preceding trial. However, this effect depended on task demand and participant group: reductions were observed in controls for both subsequent press and no-press trials during the 2-back task, whereas in NF1 participants, a reduction was detected only on subsequent no-press trials. No significant post-response differences were detected during the 0-back task. This reduction, together with the hierarchy of mean values across the four outcomes, provides a mechanistic view of the observed behavioural patterns in post-motor modulation of working memory performance. Furthermore, although trajectory reorientation can theoretically arise from either phase-induced or amplitude-induced reorientation, the observed effect stems from the phase-induced contribution. This pattern cannot be reduced to phase synchrony, as measured by the Kuramoto synchrony parameter, in which the corresponding pattern is absent. This distinction is important: changes in the direction of the brain-state trajectory can reflect changes in the phases of individual signals without necessarily being accompanied by changes in their overall phase synchrony.

We consider these findings in the context of studies investigating the effects of distraction and concurrent cognitive demands, the orientation of memory representations, and the extent to which shared neural substrates support both motor and cognitive aspects of task performance. We also discuss studies that have applied the same mathematical approach to characterise brain-state dynamics in entirely different paradigms. Together, these lines of research provide a broader context in which to consider how motor responses may be associated with changes in the direction of ongoing brain-state trajectories and their relationship to cognitive performance.

Our mathematical approach of using angles between adjacent displacement vectors to extract dynamical features of brain activity has precedents in human electroencephalography (EEG) analysis (see Eqs. 1 and 3 in [37], where the measure is called state instability) and neural recordings (see Eq. 13 in [39], where it is called local curvature). These studies use the same mathematical equation to investigate distinct questions across different paradigms and datasets: one examines resting-state EEG in the human brain, while the other examines visual representations through neural recordings from the macaque visual cortex. Despite these differences in experimental context, both studies use the angle between successive displacement vectors to characterise changes in the direction of state-space trajectories. This highlights the general applicability of the reorientation angle as a mathematical descriptor of state vector evolution, revealing context-dependent features of the system within a given experiment, paradigm, or recording.

Beyond studies using the same quantitative approach based on the reorientation angle, a broader literature demonstrates that the directional properties of brain state trajectories, in both large-scale brain activity and local recordings, reveal organisational and functional features of the system. Angular changes in population activity have been shown to characterise age-related dynamics and disruption of excitatory-inhibitory balance [66]. Angular segmentation of trajectories has also been used to identify different phases of hippocampal activity during seizures [40]. Russo et al. [67] also showed reproducible tangling patterns in monkey motor cortex trajectories at specific locations in brain state space, with the velocity vectors indicating the consistency of recurring patterns. Although these studies examine different properties of neural population dynamics, they collectively demonstrate that the direction and local geometry of population activity trajectories can provide information beyond changes in activity magnitude alone. In particular, they highlight how trajectory direction, changes in direction and the recurrence of trajectory patterns can reveal aspects of the temporal organisation of neural activity and the functional properties of the systems generating these dynamics.

The directional geometry of neural trajectories has also provided insight into working memory interference from external distractions. In the macaque prefrontal cortex, Parthasarathy et al. [20] showed that working memory content tends to be preserved in a subspace during distraction, with changes in trajectory direction producing parallel shifts relative to non-distracted memory encodings. Lin et al. [21] also showed that tangling features of the velocity vectors along neural trajectories during working memory are associated with whether information remains accessible and recoverable following distraction. These studies are particularly relevant to our work, in which post-response modulation of working memory performance is accompanied by directional changes in the geometry of the brain state trajectory. Related findings further demonstrate the importance of neural state-space geometry for maintaining and updating working memory representations. The direction of the neural state velocity field [68], the rotation of neural representations [7] and the orientation of neural representations [8] have been associated with the maintenance of memory content in the presence of external distractions and competing cognitive demands, as well as the allocation of attention to task-relevant information. Together, these studies highlight how the direction and geometry of neural trajectories, and the organisation of representations within neural state space, contribute to the relationship between memory maintenance, attentional demands and interference.

A fundamental observation in our study was that a motor response in one trial was followed by a reduction in the trajectory reorientation angle in the next trial. During the 2-back task, this occurred in *p-press press* trials compared with *pn-press press* trials in controls, and in *p-press no-press* trials compared with *pn-press no-press* trials in both controls and NF1 participants. A previous observation concerning the linearity and directness of neural population trajectories might provide valuable insight into this finding. Using neural recordings from the mouse visual cortex, Horrocks et al. showed that population trajectories were more direct during locomotion, which requires coordinated body movements, than during stationary periods [69]. Trajectories during locomotion exhibited fewer turns and bends than those during stationary periods. This is consistent with our observation that executing a motor response is followed by a locally smoother trajectory, reflected in a lower reorientation angle than after no motor response. The reduction in reorientation angle in our study might therefore be attributed to the coordination required to execute the press, similar to the more direct trajectories observed during locomotion.

We observed consistent slowing after motor responses in both groups and in both 0-back and 2-back tasks. In controls during the 2-back task, this slowing was accompanied by a reduction in trajectory reorientation, reflecting a change in the local directional geometry of the brain-state trajectory. This phenomenon might be related to the observation by Sohn et al. [70] that timing bias in a judgement task and the corresponding delay are associated with changes in the direction of neural activity trajectories in the frontal lobe of macaques. Although the experimental contexts differ, both findings suggest that changes in behavioural timing can be associated with changes in the direction of neural state-space trajectories. Thus, the association between changes in rapidity and the directional features of population trajectories might extend beyond working memory tasks to other experimental contexts and paradigms.

Human fMRI studies of working memory have also shown indirect but meaningful links between the direction or angle of working memory representations and performance. Yu et al. [71] showed that the rotation of working memory content representations is related to the encoding of stimulus priority. Xu [6] showed that streams of working memory information tend to become orthogonal to distraction directions, protecting them from interference. In an *n*-back working memory task, Iyer et al. [25] showed that trajectory length is associated with working memory performance. Although trajectory length and reorientation angle quantify distinct geometrical properties, both may provide complementary information about the evolution of brain-state trajectories. For example, changes in trajectory direction may be associated with differences in the path taken through state space, although the relationship between these measures depends on the lengths and directions of successive displacement vectors (see also [72] for a similar investigation of trajectory length in the context of EEG).

In the wider context of fMRI studies, Song et al. [29] examined the angle of convergence of trajectories towards an attractor and showed that convergence occurred more rapidly in attention-demanding tasks. Similarly emphasising trajectory convergence, Müller et al. connected whole-brain trajectory geometry to visuomotor learning and reaction time [30]. In a visuomotor task combining cognitive rules and motor learning, trajectories converged with repeated performance. Taken together, these studies demonstrate that different aspects of neural trajectory geometry, including length, direction, orientation, rotation and convergence, are associated with distinct aspects of cognitive function. These include the prioritisation and protection of working memory representations, susceptibility to distraction, task performance and visuomotor learning. Our findings extend this literature by suggesting that changes in the direction of whole-brain trajectories are also associated with the history of motor responses during working memory performance.

Our study shows that the brain state trajectory responds to motor-response-induced modulation in a demand-dependent manner. Post-press reductions in reorientation angle were observed during the 2-back task in both groups, but not during the 0-back task in either group. This suggests that the relationship between motor-response history and ongoing brain dynamics depends on the cognitive demands of the task. One possibility is that neural populations supporting working memory and motor preparation interact within shared or overlapping activity spaces. This is consistent with the results by Tang et al. who showed that the same population of neurons encodes working memory content and motor preparation [12]. Subspaces within the population activity space that depend minimally on each other can therefore provide a shared neural substrate for both the motor and memory aspects of the working memory task. In the context of our study, this approach might shed light on how the same population activity provides a substrate for post-motor response modulation of the reorientation angle and how these changes are associated with the behavioural patterns accompanying motor response interference.

We observed a reduction in the reorientation angle following a motor response in no-press trials in both NF1 participants and controls, together with pronounced 2-back effects on the hit rate and correct-no-press rate. In press trials, however, this reduction in reorientation angle was absent in NF1 participants. This difference might be related to impairments in some of the processes supporting working memory in NF1. Previous studies have shown that NF1 affects the recruitment of brain regions involved in maintaining and encoding information. Shilyansky et al. provided evidence that altered activity in prefrontal and striatal neurocircuitry is associated with working memory deficits in NF1 [73]. It has also been shown that networks facilitating working memory tasks are recruited differently in NF1 participants and neurotypical controls [49, 74]. Together, these findings suggest that differences in working memory performance and motor-cognitive interactions between NF1 participants and controls may be associated with differences in the recruitment and organisation of the underlying brain networks.

Another relevant feature of NF1 that might affect our observations is the different adaptation of brain activity to changing task demands. Litwińczuk et al. provided evidence of differences in the sensitivity of frontoparietal regions to new inputs and in the adjustment of their activity during working memory task performance [53]. Training has also been shown to regulate movement-related tasks in controls, whereas participants with NF1 show less adaptation [75]. These findings raise the possibility that altered adaptation to changing task demands and motor-related information contributes to the group differences observed in our study. In particular, the absence of a detectable reduction in trajectory reorientation on subsequent press trials in NF1 participants may reflect differences in how ongoing brain dynamics are adjusted following a motor response. This interpretation remains speculative, as our study does not directly measure neural adaptation or identify the processes responsible for the observed trajectory changes.

In summary, our findings provide new behavioural evidence of internal interactions between the motor aspects of the *n*-back working memory task and its cognitive demands. Our mechanistic view explains how these behavioural modulations are accompanied by corresponding changes in the local reorientation angle of the whole-brain activity trajectory. This sheds light on the neural substrates of motor-cognitive interference in working memory and provides insight into how memory content is encoded in a representation space that simultaneously carries motor response content. Our findings are consistent with previous studies highlighting the importance of trajectory direction, convergence, local reorientation angle, and the orientation of memory representations in characterising how neural activity evolves during working memory and how information may be maintained in the presence of distraction or concurrent cognitive demands.

## 4 Methods

### Participants

The NF1 group consisted of 51 participants, with a mean age of 14.5 years (standard deviation: 1.9 years) and a male-to-female ratio of 26/25. Diagnosis was based on diagnostic criteria (National Institutes of Health Consensus Development Conference. Neurofibromatosis conference statement. Arch. Neurol. 45, 575–578 (1988)) and/or molecular diagnosis of an NF1 gene mutation. Participants had to have no history of intracranial pathology, except asymptomatic optic pathway or any other asymptomatic and untreated NF1-associated white matter lesion or glioma. Selection criteria also included the absence of any history of epilepsy or any other major mental illness and no MRI contraindications.

NF1 participants taking pre-existing medications, such as stimulants, melatonin, or any other selective serotonin reuptake inhibitor, were not excluded, and their medication remained unchanged. Recruitment was carried out via the Northern UK NF-National Institute of Health. The study was conducted with local ethics committee approval (Ethics reference: 18/NW/0762, ClinicalTrials.gov Identifier: NCT04991428. Registered 5th August 2021; retrospectively registered, https://clinicaltrials.gov/ct2/show/NCT04991428), and all procedural steps and methods were carried out in accordance with relevant guidelines and regulations, whenever present. The study uses the data from Garg et al. [52] and additional, newly recruited participants described above. The data used in this study were part of a larger acquisition session.

The neurotypical control cohort consisted of 26 participants with an average age of 14.1 years (standard deviation: 2.8 years) and a male-to-female ratio of 13/13. The male-to-female ratio and average age of the neurotypical controls matched those of the NF1 participants.

### Verbal working memory task

Participants performed a 6-minute working memory n-back task [76] while fMRI data were recorded (Figs. 1 g and 3 a). The task consisted of six 0-back blocks interleaved with six 2-back blocks, each block being 30 seconds. In the 0-back condition, participants were asked whether the letter shown on the screen was the letter X. If the letter was X, they had to press a button, and if it was not X, they had to withhold. Participants had only one response button, so each trial was a binary response: press or no-press, with reaction time recorded only for press trials (Fig. 1 e, f).

In the 2-back condition, participants were asked whether the current letter matched the letter shown two stimuli earlier. For example, in the sequence S, Q, S, the participant had to press for the second S because it matched the letter presented two letters back. For the first and second stimuli of each 2-back segment, there is no valid 2-back comparison, so participants were required not to press for those first two stimuli and any press on these trials is a false alarm.

Each 30-second block of 0-back or 2-back started with 2 seconds of instruction and was followed by 9 trials summing up to 108 trials for the whole task (Fig. 4 a). Letters were presented in black on a grey screen. The stimulus presentation time and the inter-stimulus interval were 500 ms and 2,500 ms, respectively. Participants completed a practice session before entering the scanner, supervised by a researcher to ensure that they understood the task.

### Behavioural outcomes and classification by preceding motor response

For each trial, behavioural outcome was classified into one of four mutually exclusive outcomes: a *hit*, when a target stimulus was correctly detected and followed by a button press; *correct rejection*, when a non-target stimulus was correctly identified and no response was made; *miss*, when a target stimulus was presented but no response was made; and *false alarm*, when a response was made to a non-target stimulus. As a result, *press* trials include both hits and false alarms, and *no-press* trials include both correct rejections and misses. RT was available only for press trials, namely hits and false alarms.

We classified trials into four scenarios according to the motor response in the trial itself and the immediately preceding trial. Press trials following a press or a no-press were classified as *p-press press* or *pn-press press*, respectively (Fig. 1 i, j). No-press trials following a press or a no-press were classified as *p-press no-press* or *pn-press no-press*, respectively (Fig. 1 k, l and Fig. 5 b). The correctness of the preceding trial was considered only when calculating accuracy-related rates and did not enter this classification. Trial history was reset at the beginning of each nine-trial 0-back or 2-back segment.

### Behavioural data processing

For participant s and a specified task condition or trial subset, let H, M, F and C denote the numbers of hits, misses, false alarms and correct rejections, respectively. Behavioural rates were calculated as

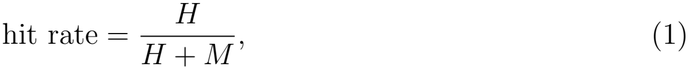

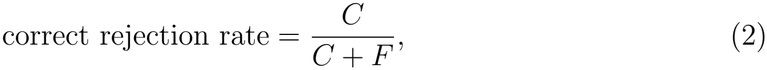

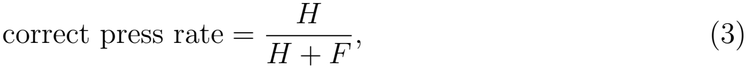

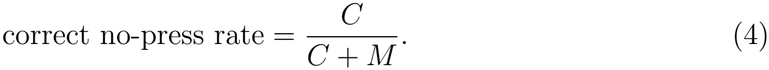

Hit and correct rejection rates describe accuracy within target and non-target trials, whereas correct press and correct no-press rates describe accuracy within executed and withheld responses. These rates were calculated using pooled trial counts within each task condition (0-back and 2-back) and each of the four motor-response scenarios.

Mean reaction time was computed separately for hits and false alarms within each task condition. Rapidity was defined as 1/RT, in s*^−^*^1^. Consequently, mean rapidity was the mean of reciprocal reaction times, rather than the reciprocal of mean reaction time.

### fMRI data acquisition and processing

The imaging data were acquired using a 3 T Philips Achieva scanner with a 32-channel head coil and a SENSE factor of 2.5. A sagittal T1-weighted MPRAGE scan was acquired for registration, with a repetition time (TR) of 8.4 ms, an echo time (TE) of 3.77 ms, a flip angle of 8°, an inversion time of 1150 ms, an in-plane resolution of 0.94 mm, and 150 slices of 1 mm thickness. A T2-weighted turbo spin echo scan was acquired for clinical assessment, with a TR of 3756 ms, a TE of 89 ms, an in-plane resolution of 0.45 mm, and 40 slices of 3 mm thickness with a 1 mm interslice gap. The dual-echo fMRI protocol developed in [77] was used to maximise the signal-to-noise ratio. The fMRI sequence comprised 36 slices with a 64 × 64 matrix, a field of view (FOV) of 224 × 126 × 224 mm, an in-plane resolution of 2.5 × 2.5 mm, and a slice thickness of 3.5 mm. The TR was 2.5 s, and the TEs were 12 and 35 ms. Each fMRI run consisted of 144 volumes.

SPM12 (Wellcome Department of Imaging Neuroscience, London, https://www.fil.ion.ucl.ac.uk/spm/) and MATLAB R2023a were used for image processing. The short- and long-echo images were extracted and combined by averaging the two echoes using the in-house MATLAB code DEToolbox [77]. Preprocessing included slice-timing correction and realignment to the first image. The origin and orientation of each anatomical T1-weighted image were inspected and corrected if needed. The first functional EPI image was co-registered to the structural T1-weighted image.

The Artifact Detection Toolbox (ART, https://www.nitrc.org/projects/artifact_detect/) was used to identify volumes affected by motion or global signal outliers. Inputs to ART included the motion parameters estimated from the short-echo images and the combined dual-echo scans. The global signal outlier threshold was three standard deviations from the mean global signal, and the motion threshold was 3 mm. Flagged volumes were censored using outlier volume regressors. Participants with 29 or more censored volumes (at least 20% of the 144 volumes) were excluded. Two NF1 participants and no neurotypical controls were excluded on this basis, leaving 51 NF1 participants and 36 neurotypical controls with usable imaging data. A further 10 controls were excluded because their behavioural responses were unavailable owing to an acquisition issue. The final sample comprised 51 NF1 participants and 26 neurotypical controls.

Unified segmentation was performed to identify grey matter, white matter and cerebrospinal fluid (CSF). Functional images were normalised to MNI space using diffeomorphic anatomical registration using exponentiated Lie algebra (DARTEL) [78] and resampled to an isotropic voxel resolution of 2 × 2 × 2 mm. A Gaussian smoothing kernel of 6 mm full width at half maximum (FWHM) in each dimension was applied for spatial smoothing.

The default denoising pipeline in the CONN toolbox [79] was used. Nuisance regressors included the default aCompCor components derived from white matter and CSF [80], session and task effects, six motion parameters, and outlier volume regressors for scans flagged by ART for excessive motion or global signal outliers. Band-pass filtering was applied over the frequency range 0.009–0.08 Hz. Voxel time series were parcellated using the Schaefer-300 atlas [81]. A time series for each of the 300 cortical parcels was obtained by averaging the time series of all voxels within that parcel.

### Cortical time series and trajectory reorientation

Mean regional BOLD signals were extracted using the 300-parcel Schaefer cortical atlas [81]. At volume t, the cortical brain state was represented by **x**(*t*) ∈ ℝ^300^. Successive displacement vectors were

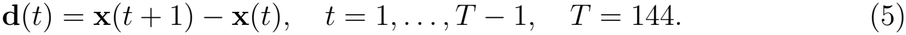

The reorientation angle was defined as the angle between successive displacement vectors:

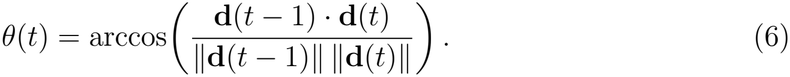

This angle is also equal to the angle between successive velocity vectors, since each velocity vector is the corresponding displacement vector multiplied by the constant 1/(2.5 s), which preserves its direction. Angles were expressed in radians and ranged from 0 to *π*, with 0 indicating continuation in the same direction.

For each participant, the trajectory reorientation angle was first calculated over the full six-minute task. The corresponding sections were then selected according to the preceding motor scenario or condition. Disjoint task blocks were not concatenated before calculating the trajectory reorientation angle or applying the Hilbert transform, since concatenation could introduce discontinuities in the signal and produce spurious angles or phase jumps.

### Alignment of imaging measures with behavioural events

To align each trial with its corresponding trajectory reorientation angle, we used the moment of the press as the temporal marker for press trials (hits and false alarms) and trial onset as the temporal marker for no-press trials (correct rejections and misses), for which there is no reaction time. To account for the hemodynamic delay, we matched each marker to the trajectory reorientation angle 5 s later.

### Phase and amplitude decomposition

To separate contributions of phase evolution and amplitude change to the displacement vector of the brain-state trajectory (Fig. 6 b–f), an analytic signal was formed independently for each parcel over the entire run using the discrete Hilbert transform. For the *j*-th ROI, we have

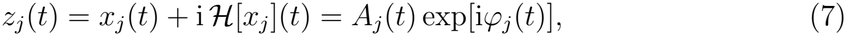

where *A_j_*(*t*) = *|z_j_*(*t*)| is the amplitude envelope and *φ_j_*(*t*) is the phase. The real BOLD signal is *x_j_*(*t*) = *A_j_*(*t*) cos *φ_j_*(*t*). For each interval, we calculated Δ*A_j_* = *A_j_*(*t* + 1) *– A_j_*(*t*) and Δ*φ_j_* = *φ_j_*(*t* + 1) *–φ_j_*(*t*), together with the endpoint means *A̅_j_* = [*A_j_*(*t* + 1) + *A_j_*(*t*)]/2 and *φ̅_j_* = [*φ_j_*(*t* + 1) + *φ_j_*(*t*)]/2. The *exact* finite-step components will be

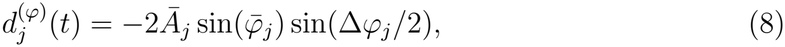

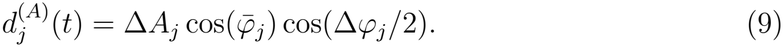

These definitions satisfy 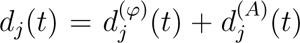 algebraically. The decomposition uses finite differences directly and does not require a small-phase-increment approximation. Presented in vector form we have **d** = **d**^(^*^φ^*^)^+**d**^(^*^A^*^)^ which combines the decomposition terms for all 300 signals. Applying equation (6) to each of **d**^(^*^φ^*^)^ and **d**^(^*^A^*^)^ separately yields the phase-induced angle *θ*^(^*^φ^*^)^ and amplitude-induced angle *θ*^(^*^A^*^)^. Although the displacement components add exactly, their reorientation angles are separate geometric measures and do not sum to the full reorientation angle; *θ* ≠ *θ*^(^*^φ^*^)^ + *θ*^(^*^A^*^)^.

### Kuramoto synchrony parameter

Instantaneous phase synchrony was calculated using the magnitude of the Kuramoto order parameter (Fig. 6 g) as:

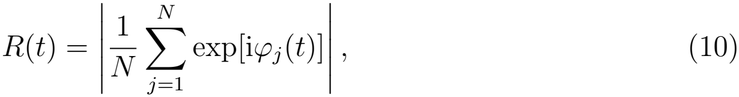

Where N=300 is the number of cortical ROIs, and *φ_j_*(*t*) is obtained from discrete Hilbert transform, also present in (7). This measure lies between 0 and 1 and weights all parcels equally, without weighting by amplitude.

### Statistics and reproducibility

The Wilcoxon signed-rank test was used for paired comparisons between conditions within the same participant group, whereas an independent-samples *t*-test was used for comparisons between groups. A one-sample *t*-test against a mean of zero was used to evaluate whether the mean of a distribution differed from zero. Mean Pearson correlation coefficients were calculated by applying the Fisher transform, averaging the transformed values, and applying the inverse transform to return the mean to the Pearson correlation scale.

Bonferroni correction was applied to the comparisons in Fig. 3, dividing the significance threshold by six for six comparisons among the four trial outcome categories and by four for four comparisons between 0-back and 2-back tasks. No multiple-comparison correction was applied to the behavioural results in Fig. 4. For comparisons of post-press modulation of trajectory reorientation in Fig. 5, the significance threshold was divided by two. The correction factors of six, four, and two corresponded to the number of comparisons in the respective sections.

Significance stars were assigned using the adjusted *p*-values where correction was applied and the unadjusted *p*-values otherwise as one star for *p <* 0.05, two stars for *p <* 0.005, and three stars for *p* ≤ 0.0005.

## CRediT Author Statement

Conceptualisation: AK, SG, CLC, LP, MM, YR; Data curation: CLC, SG; Formal analysis: AK, YR, MCL; Funding: SG, CLC; Project administration: SG, CLC, LP; Supervision: YR, SG, CLC, LP, MM; Validation: AK, YR; Writing, original draft, Writing, review: AK, CLC, LP, MCL, MM, SG, YR.

## Ethics Statement

Ethics approval for the study was obtained from the North West-Greater Manchester South Research Ethics Committee (reference: 18/NW/0762). Parents and older adolescent participants provided written informed consent, and assent was obtained from younger participants.

## Data Availability

Data for the NF1 group are available through the Sage Bionetworks data repository (https://www.synapse.org/). Researchers can request access to the data, subject to approval and data-sharing agreements.

## References

[1] Engle RW. Working Memory Capacity as Executive Attention. Current Directions in Psychological Science. 2002 Feb;11(1):19–23. Available from: 10.1111/1467-8721.00160.

[2] Gathercole SE, Pickering SJ, Knight C, Stegmann Z. Working memory skills and educational attainment: evidence from national curriculum assessments at 7 and 14 years of age. Applied Cognitive Psychology. 2004 Jan;18(1):1–16. Available from: https://onlinelibrary.wiley.com/doi/10.1002/acp.934.

[3] Baddeley A. Working Memory: Theories, Models, and Controversies. Annual Review of Psychology. 2012 Jan;63(Volume 63, 2012):1–29. Available from: https://www.annualreviews.org/content/journals/10.1146/annurev-psych-120710-100422.

[4] Hayhoe MM, Shrivastava A, Mruczek R, Pelz JB. Visual memory and motor planning in a natural task. Journal of Vision. 2003 Jan;3(1):6. Available from: 10.1167/3.1.6.

[5] Draschkow D, Kallmayer M, Nobre AC. When Natural Behavior Engages Working Memory. Current Biology. 2021 Feb;31(4):869–74.e5. Available from: https://www.sciencedirect.com/science/article/pii/S0960982220316882.

[6] Xu Y. The human posterior parietal cortices orthogonalize the representation of different streams of information concurrently coded in visual working memory. PLOS Biology. 2024 Nov;22(11):e3002915. Available from: https://journals.plos.org/plosbiology/article?id=10.1371/journal.pbio.3002915.

[7] Libby A, Buschman TJ. Rotational dynamics reduce interference between sensory and memory representations. Nature Neuroscience. 2021 May;24(5):715–26. Available from: https://www.nature.com/articles/s41593-021-00821-9.

[8] Panichello MF, Buschman TJ. Shared mechanisms underlie the control of working memory and attention. Nature. 2021 Apr;592(7855):601–5. Available from: https://www.nature.com/articles/s41586-021-03390-w.

[9] Rigotti M, Barak O, Warden MR, Wang XJ, Daw ND, Miller EK, et al. The importance of mixed selectivity in complex cognitive tasks. Nature. 2013 May;497(7451):585–90. Available from: https://www.nature.com/articles/nature12160.

[10] Fusi S, Miller EK, Rigotti M. Why neurons mix: high dimensionality for higher cognition. Current Opinion in Neurobiology. 2016 Apr;37:66–74. Available from: https://linkinghub.elsevier.com/retrieve/pii/S0959438816000118.

[11] Tran DMD, Nicholson WG, Harris JA, Harris IM, Livesey EJ. Working memory load reduces corti-cospinal suppression to former go and trained no-go cues. Scientific Reports. 2021 Jun;11(1):11544. Available from: https://www.nature.com/articles/s41598-021-91040-6.

[12] Tang C, Herikstad R, Parthasarathy A, Libedinsky C, Yen SC. Minimally dependent activity subspaces for working memory and motor preparation in the lateral prefrontal cortex. eLife. 2020 Sep;9:e58154. Available from: 10.7554/eLife.58154.

[13] van Ede F. Visual working memory and action: Functional links and bi-directional influences. Visual Cognition. 2020 Sep;28(5-8):401–13. Available from: 10.1080/13506285.2020.1759744.

[14] van Ede F, Chekroud SR, Stokes MG, Nobre AC. Concurrent visual and motor selection during visual working memory guided action. Nature Neuroscience. 2019 Mar;22(3):477–83. Available from: https://www.nature.com/articles/s41593-018-0335-6.

[15] Rottschy C, Langner R, Dogan I, Reetz K, Laird AR, Schulz JB, et al. Modelling neural correlates of working memory: A coordinate-based meta-analysis. NeuroImage. 2012 Mar;60(1):830–46. Available from: https://www.sciencedirect.com/science/article/pii/S1053811911013310.

[16] Owen AM, McMillan KM, Laird AR, Bullmore E. N-back working memory paradigm: A meta-analysis of normative functional neuroimaging studies. Human Brain Mapping. 2005 May;25(1):46–59. Available from: https://onlinelibrary.wiley.com/doi/10.1002/hbm.20131.

[17] Murphy AC, Bertolero MA, Papadopoulos L, Lydon-Staley DM, Bassett DS. Multimodal network dynamics underpinning working memory. Nature Communications. 2020 Jun;11(1):3035. Available from: https://www.nature.com/articles/s41467-020-15541-0.

[18] Finc K, Bonna K, He X, Lydon-Staley DM, Kühn S, Duch W, et al. Dynamic reconfiguration of functional brain networks during working memory training. Nature Communications. 2020 May;11(1):2435. Available from: https://www.nature.com/articles/s41467-020-15631-z.

[19] Li HH, Curtis CE. Neural population dynamics of human working memory. Current Biology. 2023 Sep;33(17):3775–84.e4. Available from: https://www.sciencedirect.com/science/article/pii/S0960982223010394.

[20] Parthasarathy A, Tang C, Herikstad R, Cheong LF, Yen SC, Libedinsky C. Time-invariant working memory representations in the presence of code-morphing in the lateral prefrontal cortex. Nature Communications. 2019 Nov;10(1):4995. Available from: https://www.nature.com/articles/s41467-019-12841-y.

[21] Lin XX, Nieder A, Jacob SN. The neuronal implementation of representational geometry in primate prefrontal cortex. Science Advances. 2023 Dec;9(50)eadh8685. Available from: https://www.science.org/doi/10.1126/sciadv.adh8685.

[22] Cornblath EJ, Ashourvan A, Kim JZ, Betzel RF, Ciric R, Adebimpe A, et al. Temporal sequences of brain activity at rest are constrained by white matter structure and modulated by cognitive demands. Communications Biology. 2020 May;3(1):1–12. Available from: https://www.nature.com/articles/s42003-020-0961-x.

[23] Saggar M, Sporns O, Gonzalez-Castillo J, Bandettini PA, Carlsson G, Glover G, et al. Towards a new approach to reveal dynamical organization of the brain using topological data analysis. Nature Communications. 2018 Apr;9(1):1399. Available from: https://www.nature.com/articles/s41467-018-03664-4.

[24] Shine JM, Breakspear M, Bell PT, Ehgoetz Martens KA, Shine R, Koyejo O, et al. Human cognition involves the dynamic integration of neural activity and neuromodulatory systems. Nature Neuroscience. 2019 Feb;22(2):289–96. Available from: https://www.nature.com/articles/s41593-018-0312-0.

[25] Iyer KK, Hwang K, Hearne LJ, Muller E, D’Esposito M, Shine JM, et al. Focal neural perturbations reshape low-dimensional trajectories of brain activity supporting cognitive performance. Nature Communications. 2022 Jan;13(1):4. Available from: https://www.nature.com/articles/s41467-021-26978-2.

[26] Eckmann JP, Kamphorst SO, Ruelle D. Recurrence Plots of Dynamical Systems. Europhysics Letters (EPL). 1987 Nov;4(9):973–7. Available from: https://iopscience.iop.org/article/10.1209/0295-5075/4/9/004.

[27] Packard NH, Crutchfield JP, Farmer JD, Shaw RS. Geometry from a Time Series. Physical Review Letters. 1980 Sep;45(9):712–6. Available from: https://link.aps.org/doi/10.1103/PhysRevLett.45.712.

[28] Song H, Shim WM, Rosenberg MD. Large-scale neural dynamics in a shared low-dimensional state space reflect cognitive and attentional dynamics. eLife. 2023 Jul;12:e85487. Available from: 10.7554/eLife.85487.

[29] Song H, Chen R, Botch TL, Braver TS, Rosenberg MD, Zacks JM, et al. Geometry of neural dynamics along the cortical attractor landscape reflects changes in attention. Nature Communications. 2026 Feb;17(1):2673. Available from: https://www.nature.com/articles/s41467-026-69041-8.

[30] Muller EJ, Munn B, Mohr H, Ruge H, Shine JM. Brain state kinematics and the trajectory of task performance improvement. NeuroImage. 2021 Nov;243:118510. Available from: https://www.sciencedirect.com/science/article/pii/S1053811921007837.

[31] Busch EL, Huang J, Benz A, Wallenstein T, Lajoie G, Wolf G, et al. Multi-view manifold learning of human brain-state trajectories. Nature Computational Science. 2023 Mar;3(3):240–53. Available from: https://www.nature.com/articles/s43588-023-00419-0.

[32] Burov S, Tabei SMA, Huynh T, Murrell MP, Philipson LH, Rice SA, et al. Distribution of directional change as a signature of complex dynamics. Proceedings of the National Academy of Sciences. 2013 Dec;110(49):19689–94. Available from: https://www.pnas.org/doi/10.1073/pnas.1319473110.

[33] Ginoux JM, Rossetto B, Chua LO. SLOW INVARIANT MANIFOLDS AS CURVATURE OF THE FLOW OF DYNAMICAL SYSTEMS. International Journal of Bifurcation and Chaos. 2008 Nov;18(11):3409–30. Available from: https://www.worldscientific.com/doi/abs/10.1142/S0218127408022457.

[34] Ginoux JM, Letellier C. Flow curvature manifolds for shaping chaotic attractors: Rossler-like systems. Journal of Physics A: Mathematical and Theoretical. 2009 Jul;42(28):285101. ArXiv:1408.3917 [math.DS]. Available from: http://arxiv.org/abs/1408.3917.

[35] Haller G, Aksamit N, Encinas-Bartos AP. Quasi-objective coherent structure diagnostics from single trajectories. Chaos: An Interdisciplinary Journal of Nonlinear Science. 2021 Apr;31(4):043131. Available from: 10.1063/5.0044151.

[36] Aksamit NO, Encinas-Bartos AP, Haller G, Rival DE. Relative fluid stretching and rotation for sparse trajectory observations. Journal of Fluid Mechanics. 2024 Oct;996:A40. Available from: https://www.cambridge.org/core/journals/journal-of-fluid-mechanics/article/relative-fluid-stretching-and-rotation-for-sparse-trajectory-observations/B42C9FDC1FB6081F80C0CB13E95219E0.

[37] Menceloglu M, Grabowecky M, Suzuki S. EEG state-trajectory instability and speed reveal global rules of intrinsic spatiotemporal neural dynamics. PLOS ONE. 2020 Aug;15(8):e0235744. Available from: https://journals.plos.org/plosone/article?id=10.1371/journal.pone.0235744.

[38] Singh R, Zhang Y, Bhaskar D, Srihari V, Tek C, Zhang X, et al. Deep multimodal representations and classification of first-episode psychosis via live face processing. Frontiers in Psychiatry. 2025 Feb;16. Available from: https://www.frontiersin.org/journals/psychiatry/articles/10.3389/fpsyt.2025.1518762/full.

[39] Henaff OJ, Bai Y, Charlton JA, Nauhaus I, Simoncelli EP, Goris RLT. Primary visual cortex straightens natural video trajectories. Nature Communications. 2021 Oct;12(1):5982. Available from: https://www.nature.com/articles/s41467-021-25939-z.

[40] Mueller JS, Tescarollo FC, Huynh T, Brenner DA, Valdivia DJ, Olagbegi K, et al. Ictogenesis proceeds through discrete phases in hippocampal CA1 seizures in mice. Nature Communications. 2023 Sep;14(1):6010. Available from: https://www.nature.com/articles/s41467-023-41711-x.

[41] Kuzmina E, Kriukov D, Lebedev M. Neuronal travelling waves explain rotational dynamics in experimental datasets and modelling. Scientific Reports. 2024 Feb;14(1):3566. Available from: https://www.nature.com/articles/s41598-024-53907-2.

[42] Thomas SJ, Gonsalvez CJ, Johnstone SJ. Sequence effects in the Go/NoGo task: Inhibition and facilitation. International Journal of Psychophysiology. 2009 Dec;74(3):209–19. Available from: https://www.sciencedirect.com/science/article/pii/S0167876009002220.

[43] Schuch S, Koch I. Response-repetition effects in task switching with and without response execution. Acta Psychologica. 2010 Nov;135(3):302–9. Available from: https://www.sciencedirect.com/science/article/pii/S0001691810001447.

[44] Yashar A, Makovski T, Lamy D. The role of motor response in implicit encoding: Evidence from intertrial priming in pop-out search. Vision Research. 2013 Dec;93:80–7. Available from: https://www.sciencedirect.com/science/article/pii/S0042698913002563.

[45] Scheil J, Kleinsorge T. No-go trials in task switching: effects on the task-set and task-space level. Psychological Research. 2022 Jun;86(4):1097–107. Available from: 10.1007/s00426-021-01566-7.

[46] Szmalec A, Verbruggen F, Vandierendonck A, Kemps E. Control of interference during working memory updating. Journal of Experimental Psychology: Human Perception and Performance. 2011;37(1):137–51.

[47] Hyman SL, Shores A, North KN. The nature and frequency of cognitive deficits in children with neurofibromatosis type 1. Neurology. 2005 Oct;65(7):1037–44. Available from: https://www.neurology.org/doi/10.1212/01.wnl.0000179303.72345.ce.

[48] Tomson SN, Schreiner MJ, Narayan M, Rosser T, Enrique N, Silva AJ, et al. Resting state functional MRI reveals abnormal network connectivity in neurofibromatosis 1. Human Brain Mapping. 2015 Nov;36(11):4566–81. Available from: https://onlinelibrary.wiley.com/doi/10.1002/hbm.22937.

[49] Ibrahim AFA, Montojo CA, Haut KM, Karlsgodt KH, Hansen L, Congdon E, et al. Spatial working memory in neurofibromatosis 1: Altered neural activity and functional connectivity. NeuroImage : Clinical. 2017 Jun;15:801–11. Available from: https://www.ncbi.nlm.nih.gov/pmc/articles/PMC5501884/.

[50] Sawyer C, Green J, Lim B, Pobric G, Jung J, Vassallo G, et al. Neuroanatomical correlates of working memory performance in Neurofibromatosis 1. Cerebral Cortex Communications. 2022 Apr;3(2):tgac021. Available from: 10.1093/texcom/tgac021.

[51] Booth SJ, Garg S, Brown LJE, Green J, Pobric G, Taylor JR. Aberrant oscillatory activity in neurofibromatosis type 1: an EEG study of resting state and working memory. Journal of Neurodevelopmental Disorders. 2023 Aug;15(1):27.

[52] Garg S, Williams S, Jung J, Pobric G, Nandi T, Lim B, et al. Non-invasive brain stimulation modulates GABAergic activity in neurofibromatosis 1. Scientific Reports. 2022 Oct;12(1):18297. Available from: https://www.nature.com/articles/s41598-022-21907-9.

[53] Litwinczuk MC, Garg S, Lea-Carnall C, Trujillo-Barreto NJ. Disrupted Frontoparietal Dynamics in Neurofibromatosis Type 1: Reduced Sensitivity and Atypical Modulation During Working Memory. Human Brain Mapping. 2026 Feb;47(2):e70464. Available from: https://onlinelibrary.wiley.com/doi/10.1002/hbm.70464.

[54] Wild A, Tziraki M, Lea-Carnall C, Garg S. A Systematic Review of Functional Brain Imaging Studies in Neurofibromatosis 1. Neuropsychology Review. 2026 May. Available from: 10.1007/s11065-026-09695-9.

[55] Litwinczuk MC, Donoghue T, Taylor J, Pobric G, Lea-Carnall C, Garg S. Altered Aperiodic EEG Activity in Adolescents with Neurofibromatosis Type 1. bioRxiv; 2026. ISSN: 2692-8205 Pages: 2026.09.28.754984 Section: New Results. Available from: https://www.biorxiv.org/content/10.64898/2026.09.28.754984v1.

[56] Morris SM, Acosta MT, Garg S, Green J, Huson S, Legius E, et al. Disease Burden and Symptom Structure of Autism in Neurofibromatosis Type 1: A Study of the International NF1-ASD Consortium Team (INFACT). JAMA Psychiatry. 2016 Dec;73(12):1276–84. Available from: 10.1001/jamapsychiatry.2016.2600.

[57] Hou Y, Song J, Liu D, Wolters PL, Klein-Tasman BP, Walsh KS, et al. Attention-deficit/hyperactivity disorder in neurofibromatosis type 1. Developmental Medicine & Child Neurology;n/a(n/a). Available from: https://onlinelibrary.wiley.com/doi/abs/10.1111/dmcn.70423.

[58] Gutmann DH, Ferner RE, Listernick RH, Korf BR, Wolters PL, Johnson KJ. Neurofibromatosis type 1. Nature Reviews Disease Primers. 2017 Feb;3(1):17004. Available from: https://www.nature.com/articles/nrdp20174.

[59] Wallace MR, Marchuk DA, Andersen LB, Letcher R, Odeh HM, Saulino AM, et al. Type 1 Neurofibromatosis Gene: Identification of a Large Transcript Disrupted in Three NF1 Patients. Science. 1990 Jul;249(4965):181–6. Available from: https://www.science.org/doi/10.1126/science.2134734.

[60] Danielmeier C, Ullsperger M. Post-Error Adjustments. Frontiers in Psychology. 2011 Sep;2. Available from: https://www.frontiersin.org/journals/psychology/articles/10.3389/fpsyg.2011.00233/full.

[61] Hajonides JE, Ede Fv, Stokes MG, Nobre AC, Myers NE. Multiple and Dissociable Effects of Sensory History on Working-Memory Performance. Journal of Neuroscience. 2023 Apr;43(15):2730–40. Available from: https://www.jneurosci.org/content/43/15/2730.

[62] Kleinsorge T. Response repetition benefits and costs. Acta Psychologica. 1999 Dec;103(3):295–310. Available from: https://www.sciencedirect.com/science/article/pii/S0001691899000475.

[63] Schacherer J, Hazeltine E. Response-repetition costs reflect changes to the representation of an action. Psychonomic Bulletin & Review. 2022 Dec;29(6):2146–54. Available from: 10.3758/s13423-022-02115-y.

[64] Benedetto A, Ho HT, Morrone MC. The Readiness Potential Correlates with Action-Linked Modulation of Visual Accuracy. eNeuro. 2022 Nov;9(6). Available from: https://www.eneuro.org/content/9/6/ENEURO.0085-22.2022.

[65] Nasrawi R, Mautner-Rohde M, van Ede F. Memory load influences our preparedness to act on visual representations in working memory without affecting their accessibility. Progress in Neurobiology. 2025 Feb;245:102717. Available from: https://www.sciencedirect.com/science/article/pii/S0301008225000085.

[66] Wirak GS, Florman J, Alkema MJ, Connor CW, Gabel CV. Age-associated changes to neuronal dynamics involve a disruption of excitatory/inhibitory balance in C. elegans. eLife. 2022 Jun;11:e72135. Available from: 10.7554/eLife.72135.

[67] Russo AA, Bittner SR, Perkins SM, Seely JS, London BM, Lara AH, et al. Motor Cortex Embeds Muscle-like Commands in an Untangled Population Response. Neuron. 2018 Feb;97(4):953–66.e8. Available from: https://www.cell.com/neuron/abstract/S0896-6273(18)30007-2.

[68] Mante V, Sussillo D, Shenoy KV, Newsome WT. Context-dependent computation by recurrent dynamics in prefrontal cortex. Nature. 2013 Nov;503(7474):78–84. Available from: https://www.nature.com/articles/nature12742.

[69] Horrocks EAB, Rodrigues FR, Saleem AB. Flexible neural population dynamics govern the speed and stability of sensory encoding in mouse visual cortex. Nature Communications. 2024 Jul;15(1):6415. Available from: https://www.nature.com/articles/s41467-024-50563-y.

[70] Sohn H, Narain D, Meirhaeghe N, Jazayeri M. Bayesian Computation through Cortical Latent Dynamics. Neuron. 2019 Sep;103(5):934–47.e5. Available from: https://www.sciencedirect.com/science/article/pii/S0896627319305628.

[71] Yu Q, Teng C, Postle BR. Different states of priority recruit different neural representations in visual working memory. PLOS Biology. 2020 Jun;18(6):e3000769. Available from: https://journals.plos.org/plosbiology/article?id=10.1371/journal.pbio.3000769.

[72] Wang MB, G’Sell M, Castellano JF, Richardson RM, Ghuman AS. A week in the life of the human brain reveals stable states punctuated by chaotic-like transitions. Nature Communications. 2026 Jun;17(1):7215. Available from: https://www.nature.com/articles/s41467-026-73347-y.

[73] Shilyansky C, Karlsgodt KH, Cummings DM, Sidiropoulou K, Hardt M, James AS, et al. Neurofibromin regulates corticostriatal inhibitory networks during working memory performance. Proceedings of the National Academy of Sciences. 2010 Jul;107(29):13141–6. Available from: https://www.pnas.org/doi/abs/10.1073/pnas.1004829107.

[74] Litwinczuk MC, Trujillo-Barreto NJ, Jung J, Yang Y, Garg S, Lea-Carnall C. Working memory impairments in Neurofibromatosis Type 1 are explained by disrupted functional connectivity and network controllability. bioRxiv; 2026. ISSN: 2692-8205 Pages: 2025.04.10.648210 Section: New Results. Available from: https://www.biorxiv.org/content/10.1101/2025.04.10.648210v5.

[75] Zimerman M, Wessel MJ, Timmermann JE, Granstrom S, Gerloff C, Mautner VF, et al. Impairment of Procedural Learning and Motor Intracortical Inhibition in Neurofibromatosis Type 1 Patients. EBioMedicine. 2015 Oct;2(10):1430–7. Available from: https://www.sciencedirect.com/science/article/pii/S2352396415301183.

[76] Kirchner WK. Age differences in short-term retention of rapidly changing information. Journal of Experimental Psychology. 1958;55(4):352–8.

[77] Halai AD, Parkes LM, Welbourne SR. Dual-echo fMRI can detect activations in inferior temporal lobe during intelligible speech comprehension. NeuroImage. 2015 Nov;122:214–21. Available from: https://www.sciencedirect.com/science/article/pii/S1053811915004577.

[78] Ashburner J. A fast diffeomorphic image registration algorithm. NeuroImage. 2007 Oct;38(1):95–113. Available from: https://www.sciencedirect.com/science/article/pii/S1053811907005848.

[79] Whitfield-Gabrieli S, Nieto-Castanon A. *Conn* : A Functional Connectivity Toolbox for Correlated and Anticorrelated Brain Networks. Brain Connectivity. 2012 Jun;2(3):125–41. Available from: https://journals.sagepub.com/doi/10.1089/brain.2012.0073.

[80] Behzadi Y, Restom K, Liau J, Liu TT. A component based noise correction method (CompCor) for BOLD and perfusion based fMRI. NeuroImage. 2007 Aug;37(1):90–101. Available from: https://www.sciencedirect.com/science/article/pii/S1053811907003837.

[81] Schaefer A, Kong R, Gordon EM, Laumann TO, Zuo XN, Holmes AJ, et al. Local-Global Parcellation of the Human Cerebral Cortex from Intrinsic Functional Connectivity MRI. Cerebral Cortex. 2018 Sep;28(9):3095–114. Available from: 10.1093/cercor/bhx179.

[82] Lang ZQ, Billings SA. Output frequency characteristics of nonlinear systems. International Journal of Control. 1996 Aug;64(6):1049–67. Available from: 10.1080/00207179608921674.

