## Supplementary Material for "Trajectory reorientation reflects the dynamics underlying motor-cognitive modulation in working memory"

Here we examine whether the band-pass filtering applied during fMRI preprocessing, which retains frequencies between 0.009 and 0.08 Hz, removes the effect studied here from the trajectory reorientation angle signal.

We begin with a theoretical argument. Removing a frequency band from individual time series that are subsequently combined to construct a state vector trajectory does not necessarily remove the same frequency band from nonlinear features extracted from that trajectory. Lang and Billings (1996) studied how nonlinear systems and nonlinear measures can produce output frequencies outside the frequency range of their inputs [82]. Since the reorientation angle between adjacent displacement vectors is a nonlinear measure, its frequency content can extend beyond the band retained during preprocessing.

This is an essential check because the trial-level effect investigated here concerns changes in trajectory reorientation between successive trials, depending on whether the preceding trial involved a press or a no-press. Trials occur every 3 s, corresponding to a frequency outside the band retained in the BOLD signals. Constructing a high-dimensional state vector alone does not restore removed frequencies. Rather, the nonlinear measure, in this case the trajectory reorientation angle, can generate additional frequencies through nonlinear combinations of the frequencies retained in the signals.

To further investigate the relationship between trajectory reorientation calculated from raw and band-pass-filtered signals, we conducted a computational experiment. We generated random time series with the same number of time points, sampling rate, and number of ROIs as the experimental data. These random time series contained frequencies across the range permitted by their length and sampling rate. We then applied the same band-pass filtering used for the experimental fMRI data. For each realisation, we calculated trajectory reorientation time series from both the raw and filtered signals and obtained their Pearson correlation coefficient and corresponding $p$-value. Repeating this procedure for 10,000 realisations yielded 10,000 correlation coefficients and $p$-values. Supplementary Fig. 7 presents the distribution of these correlations.

We observed a consistent positive correlation between trajectory reorientation calculated from raw and filtered signals, with a mean correlation of 0.162 (95% CI 0.1604 to 0.1636). The test of whether the mean differed from zero returned a $p$-value reported as $10^{-323}$ for the $t$-test and zero (within the numerical precision of the Python calculation) for Fisher's combined test. The mean correlation indicates a weak association, while the statistical results indicate that this positive association is consistent and reliable across realisations.

These results support retaining the benefits of band-pass filtering while investigating trajectory reorientation. This is relevant because respiratory effects typically occur between 0.2 and 0.4 Hz, a range that includes the frequency corresponding to trials occurring every 3 s. Band-pass filtering therefore helps remove respiratory noise, while the nonlinear trajectory reorientation measure can contain frequencies outside the retained band.

The results of this appendix should be considered alongside the shuffling tests in Fig. 5 d, f, and j, which showed that shuffling the behavioural trial outcome labels removed the observed differences in trajectory reorientation between post-press and post-no-press trials.

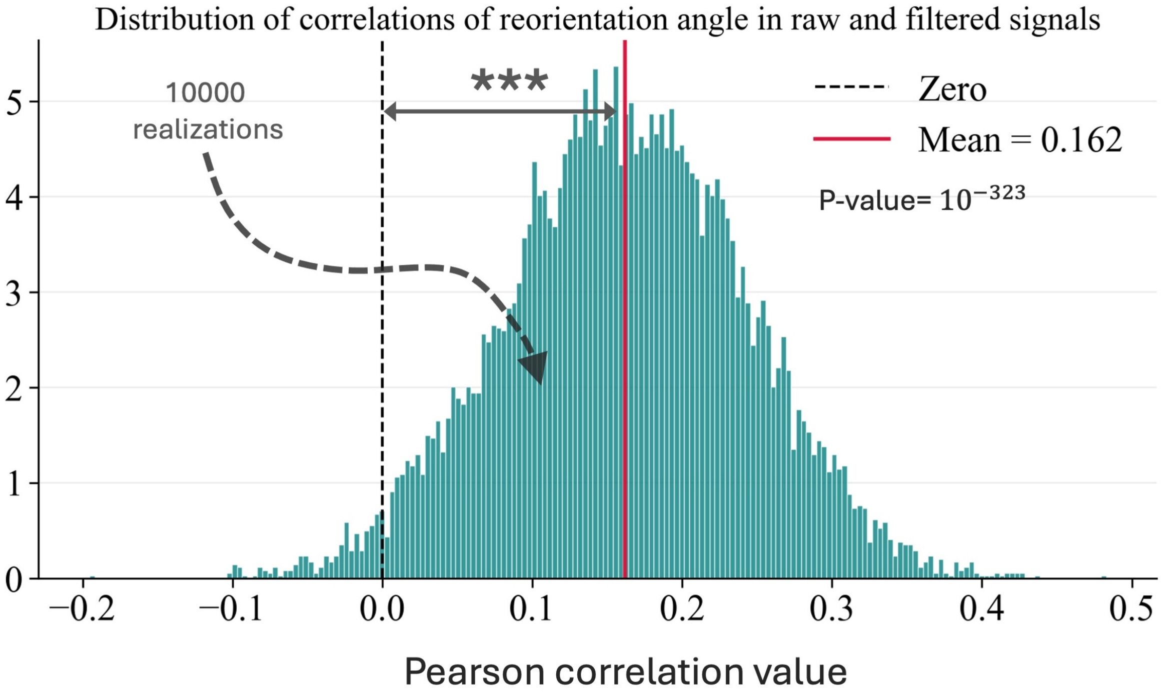


Figure 7: **Correlation between trajectory reorientation calculated from raw and band-pass-filtered random signals.** Random time series were generated with the same number of time points, sampling rate, and number of ROIs as the experimental fMRI data. For each realisation, trajectory reorientation was calculated from both the raw signals and the same signals after band-pass filtering between 0.009 and 0.08 Hz. The histogram shows the Pearson correlations between the two trajectory reorientation time series across 10,000 realisations. The dashed black line marks zero correlation, and the solid red line marks the mean correlation of 0.162 (95% CI 0.1604 to 0.1636). The mean differed significantly from zero, with the calculated $p$-value reported as $10^{-323}$. The distribution indicates a weak but consistent and reliable positive association between trajectory reorientation calculated from raw and filtered signals.
